# Epithelial Sam68 is a regulator of barrier integrity and intestinal inflammation in ulcerative colitis

**DOI:** 10.64898/2026.12.12.773448

**Authors:** Vemana Gowd, Jordan Cress, Fan Zhang, Shrikanth C Basavarajappa, Luca Martino, David Buchner, Wendy A Goodman, Frederic Fiore, Fabio Cominelli, Theresa Pizarro, Parameswaran Ramakrishnan

**Affiliations:** Department of Pathology, School of Medicine, Case Western Reserve University, Cleveland, OH 44106; Case Digestive Health Research Institute, Case Western University School of Medicine, Cleveland, OH 44106, USA; Department of Genetics and Genome Sciences, Case Western Reserve University School of Medicine, Cleveland, Ohio, USA; Centre d’Immunophénomique (CIPHE), Aix Marseille Université, INSERM, CNRS, PHENOMIN, Celphedia, Marseille, France.; Louis Stokes Veterans Affairs Medical Center, 10701 East Blvd, Cleveland, Ohio 44106, USA; The Case Comprehensive Cancer Center, Case Western Reserve University, 2103 Cornell Road, Cleveland, Ohio 44106, USA; Department of Biochemistry, Case Western Reserve University, 2109 Adelbert Road, Cleveland, Ohio 44106, USA; University Hospitals-Cleveland Medical Center, 11100 Euclid Ave, Cleveland, Ohio 44106, USA

**Keywords:** Sam68, Intestinal Epithelial Cells, NF-κB, Claudin-2, Intestinal epithelial barrier, Tight junction, inflammation

## Abstract

**Background & Aims:** Ulcerative colitis (UC) is characterized by epithelial barrier disruption and unresolved inflammation, with TNF signaling central to pathogenesis. We previously identified Sam68 as an adaptor protein in TNF signaling, upregulated in UC colon tissue, but its function in intestinal epithelial cells (IECs) was undefined. We aimed to define the role and mechanism of epithelial Sam68 in barrier dysfunction and intestinal inflammation.

**Methods:** We generated IEC-specific Sam68 conditional knockout (IEC-Sam68 cKO) mice and assessed DSS-induced epithelial injury and chronic inflammation in IEC-Sam68 cKO/TNF^ΔARE^ (TNF-overexpressing) mice. T-cell transfer colitis model was used to assess Sam68 function in T cells. Mechanism was addressed by RNA sequencing of 3D colonic organoids, subcellular fractionation, co-immunoprecipitation, p65 overexpression and *CLDN2* promoter occupancy assays following TNF stimulation.

**Results:** Epithelial Sam68 deficiency protected against DSS-induced epithelial damage and chronic intestinal inflammation in TNF^ΔARE^ mice, with attenuated claudin-2 upregulation and preserved epithelial integrity. Transfer of Sam68-deficient T cells into Rag2^−/−^ mice induced colitis comparable to wild-type cells, localizing the requirement to the epithelium. Organoid RNA sequencing revealed a blunted TNF-induced inflammatory gene profile upon Sam68 loss. Sam68 deficiency impaired *CLDN2* transcription induced by TNF and by p65 overexpression, indicating both cytoplasmic and nuclear functions. Sam68 inducibly associated with the IκBα–NF-κB complex in the cytoplasm and bound p65, c-Rel and p50 in both compartments, and occupied the *CLDN2* promoter with NF-κB.

**Conclusion:** Sam68 is an essential epithelial component coupling TNF-induced NF-κB activation to claudin-2-mediated barrier dysfunction, from cytoplasmic assembly to promoter occupancy. Targeting Sam68 may limit barrier-disruptive inflammatory signaling in UC.

## Introduction

Ulcerative colitis (UC) is a chronic, idiopathic inflammatory bowel disease (IBD) characterized by continuous mucosal inflammation of the colon, beginning in the rectum and extending proximally.^1^ Clinically, UC alternates between inflammatory flare-ups and remission.^2^ Persistent inflammation predisposes patients to severe complications resulting from sustained immune activation and excessive production of pro-inflammatory mediators,^3,4^ underscoring the need to better understand its molecular drivers.^5,6^ Tumor necrosis factor (TNF) is one such mediator that exhibits pleiotropic functions in the pathogenesis of intestinal inflammation.^7^ TNF amplifies inflammatory cascades and induces chemokine production that recruits proinflammatory myeloid cells to the colon.^8^ TNF also controls intestinal barrier functions by regulating intestinal epithelial cell (IEC) apoptosis, expression of tight junction (TJ) proteins and mucus secretion.^9^ Consistent with its role in IBD pathogenesis, TNF levels are consistently elevated in patients with UC.^7^ Anti-TNF therapies have improved outcomes for many patients with UC; however, a substantial proportion of patients do not respond or lose response over time, underscoring the need for more effective and personalized therapeutic approaches. TNFR also serve as critical regulator of intestinal barrier function by directly modulating stability and assembly of TJ proteins, which regulate paracellular permeability and barrier integrity.^10,11^ Inflammatory signaling pathways actively remodel TJ architecture in IBD.^11,12^ TNF-mediated signaling converge to impair barrier function by altering cytoskeletal dynamics and modulating the expression of pore-forming TJ proteins, including claudin-2.^11,13^ TNFR-dependent signaling creates a self-perpetuating inflammatory environment.^14^ Notably, we have previously shown that this process requires the adapter protein, Src associated substrate in mitosis of 68 kDa (Sam68) to induce inflammatory gene expression.^15,16^

Sam68 is a multifunctional RNA-binding protein implicated in RNA metabolism including alternative splicing and mRNA transport, signal transduction and transcriptional regulation of genes involved in immune responses, epithelial homeostasis, and cancer.^15–17^ Sam68 is overexpressed in cancer, chronic inflammatory diseases, such as IBD and arthritis, as well as arterial injury.^17–21^ The higher levels of Sam68 measured in IBD patients positively correlates with disease activity via increased apoptosis and NF-ĸB activation.^21^ Furthermore, the role of Sam68 in NF-ĸB dependent inflammation and inhibition of wound healing processes has been linked to worsened disease outcomes in patients with various inflammatory disorders.^18^ While we have shown a proinflammatory role for Sam68 and that its global deficiency protects mice from experimental colitis,^17^ its cell type specific functions in the intestine, remain unknown. Accumulating evidence indicates that IECs are active regulators of mucosal immune and inflammatory responses as well as barrier integrity in UC.^22,23^ Hence, to delineate the IEC-specific role of Sam68 in intestinal inflammation, we generated IEC-Sam68 conditional KO (IEC-Sam68 cKO) mice. We utilized dextran sulfate sodium (DSS)-induced acute and chronic injury models to delineate the epithelial role of Sam68 in chemical injury-driven intestinal inflammation and tissue repair. To extend these findings into a more translationally relevant context, we generated IEC-Sam68 cKO mice in TNF^ΔARE^ background, which overexpress TNF that results in chronic intestinal inflammation. We found that Sam68 deficiency significantly blocked intestinal inflammation and barrier dysfunction in both models. Mechanistically, Sam68 was found essential for the binding of NF-κB subunits, p65, c-Rel and p50 to the claudin-2 promoter regulating its transcription. By defining the role of Sam68 in epithelial-specific inflammatory signaling and TJ regulation, this study bridges a critical gap in our understanding of how epithelial networks translate inflammatory cues into barrier dysfunction and chronic intestinal inflammation in UC.

## Materials and methods

Full experimental protocols and technical details are provided in the Supplementary Materials and Methods.

### Reagents, antibodies and cells

Details of all reagents and antibodies, cell lines used and their respective cell culture requirements are provided in the Supplementary Materials and Methods.

### Ethics

All mice were handled in accordance with the National Institute of Health (NIH) guidelines under protocol (#2013-0134) approved by the Case Western Reserve University’s Institutional Animal Case and Use Committee. All the experiments were performed in compliance with animal use guidelines and the above ethical approval.

### Mice

All animals were housed in the animal facility at Case Western Reserve University. Sam68 intestinal epithelial cell-specific knockout (IEC-Sam68 cKO) mice were generated by crossing Sam68 floxed mice (generated in-house) with Villin-Cre transgenic mice (Jackson Laboratory). Age- and sex-matched WT littermates were used as controls in all experiments. TNF^ΔARE^ mice were obtained from Fabio Cominelli and Mouse Models Core of the Cleveland Digestive Diseases Research Core Center (DDRCC), Case Western Reserve University. TNF^ΔARE^/IEC-Sam68 cKO mice were generated by crossing TNF^ΔARE^ mice with IEC-Sam68 cKO mice. *Rag2*^-/-^ knockout mice (B6.Cg-Rag2tm1.1Cgn/J, Jackson Laboratory, Stock No. 033526) were used for modeling adoptive T-cell transfer colitis. All mice were co-housed under specific pathogen free (SPF) conditions, fed standard laboratory chow (Harlan Teklad, Indianapolis, IN), and maintained on a 12-hour light/dark cycle.

### Generation of Sam68 conditional knockout mice

Sam68 flippase recognition target (FRT) conditional-ready ES cell **(JM8A3.N1)** injections and generation of frozen sperm (Strain EM:11963 (C57BL/6-Khdrbs1<tm1a(EUCOMM)Hmgu>/Orl) were done by Phenomin-CIPHE, Marseille, France, which transmitted the mutant **tm1a** allele, is clone **E05** (https://www.mousephenotype.org/data/alleles/MGI:893579/tm1a(EUCOMM)Hmgu?alleleSymbol=tm1a(EUCOMM)Hmgu#esCell). These projects were carried out within the framework of the EUCOMM/KOMP/IMPC consortium. We purchased the sperm from European Mouse Mutant Archive (EMMA) and generated FRT Sam68 mice in C57BL/6J background by IVF at our animal facility. This FRT mice harbors an Exon 2 targeted gene trapped Tm1a allele, with KI LacZ tracking inducing a KO allele. To generate conditional KO, LacZ/Néo Cassette was deleted by mating FRT Sam68 mice with flippase mice (FLPe) in C57BL6/J background (Strain # 009086, Jackson lab) to generate Tm1c Sam68 cKO floxed allele. The final IEC-specific Sam68 cKO mice with Tm1d allele was generated by breeding Tm1c with Villin-Cre 1000 mice (Strain # 021504, Jackson Lab).

For genotyping, DNA was isolated from mouse ear snips using the HotSHOT method. PCR was performed using DreamTaq PCR Master Mix (Thermo Fisher) following manufacturer’s instructions. Primers used for PCR are listed in Supplementary **Table S1**.

### Validation of IEC-specific Sam68 deletion

IEC-specific deletion of Sam68 was validated by Western blot analysis of epithelial and non-epithelial fractions isolated from mouse colon tissues. Colons were thoroughly washed in ice-cold PBS and subjected to EDTA-based epithelial stripping to selectively detach IECs, as described previously with slight modifications.^24^ More details are provided in the Supplementary Materials and Methods.

### Animal Experiments

Detailed descriptions of all animal experimental procedures are provided in the Supplementary Materials and Methods.

### Primary intestinal organoids

Mouse colon organoids were established as previously described with minor modifications.^17,24^ Detailed procedures for the isolation, establishment, and culture of mouse colonic organoids are provided in the Supplementary Materials and Methods.

### Immunoprecipitation and western blotting

Upon stimulation the cells were lysed in hypotonic cytoplasmic lysis buffer (10 mM HEPES pH 7.6, 10 mM KCl, 0.1 mM EDTA, 0.1 mM EGTA, 1X protease inhibitor cocktail in dH_2_O) for 15 min on ice. At the end of incubation, a final concentration of 0.625% NP40 was added to each sample and vortexed to disrupt cellular membranes. Lysates were centrifuged at 12,000 g for 30 s and supernatants were collected as cytoplasmic lysates. Remaining nuclear pellets were washed with hypotonic cytoplasmic lysis buffer 1X. Nuclear pellets were then lysed with hypertonic nuclear lysis buffer (20 mM HEPES pH 7.6, 400 mM NaCl, 1 mM EDTA, 1 mM EGTA, 1X protease inhibitor cocktail in dH_2_O) for 30 min on ice. Lysates were cleared at 12,000 g for 10 min at 4 ℃ and supernatants were collected following centrifugation. Protein levels were normalized using BCA assay (ThermoFisher Scientific). For immunoprecipitation, cytoplasmic lysates were supplemented with NaCl, and nuclear lysates were diluted with salt free lysis buffer to obtain a final salt concentration of 150 mM in each sample. Lysates were rotated at 4 ℃ overnight with protein G beads (Invitrogen) against Sam68 antibody. Following immunoprecipitation, beads were washed with lysis buffer and heated at 95 ℃ for 5 min with nonreducing 1X Laemmli sample buffer. For Western blot analysis, lysates were resolved through 9% SDS-PAGE gels. Proteins from the gel were transferred onto nitrocellulose membranes, probed using the indicated antibodies, and visualized by enhanced chemiluminescence assay.

### Oligonucleotide pulldown assay

Oligonucleotide pulldown assay was performed using biotinylated *CLDN2* promoter sequence as previously described.^25^ Briefly, nuclear lysates were normalized to 100 µg of total protein and NaCl concentration in the buffer was adjusted to 150 mM. Lysates were incubated with 1 µg of biotinylated oligonucleotides and 6 µg sheared salmon sperm DNA along with neutravidin agarose beads (Thermo Scientific) for overnight. To assess Sam68 and NF-κB complexes bound to the oligonucleotide, beads were washed with lysis buffer and heated at 95 ^°^C for 5 min with nonreducing 1X Laemmli sample buffer and the samples were analyzed by Western blotting. *CLDN2* oligonucleotide containing NF-κB binding sequencing was as follows: forward: CAGATGGCCCAGGGAATTTCAGGGCCCCCTCT, reverse: AGAGGGGGCCCTGAAATTCCCTGGGCCATCTG.

### Statistical analysis

Data analysis was performed using GraphPad Prism 10 (GraphPad Software, San Diego, CA). All the data are shown as mean ± SEM unless otherwise noted. For direct comparison of two groups, statistical significance was assessed using two-tailed unpaired Student’s t tests. Statistical significance of experiments containing multiple groups were assessed using one-way analysis of variance (ANOVA) with Tukey corrections. p values < 0.05 were considered significant.

## Results

### Generation of IEC-specific Sam68 conditional knockout mice

We generated floxed Sam68 mice in our animal facility using Sam68 FRT conditional-ready frozen sperm purchased from European Mouse Mutant Archive. In a two-step process, first generating FRT Sam68 mice, and then mating them with FLPe mice (Jackson Labs) **(Figure 1A)**. IEC-Sam68 cKO mice were generated by mating floxed Sam68 mice with Villin-Cre 1000 mice (Jackson Labs) **(Figure 1A)**. We identified IEC-Sam68 cKO mice which harbored the FRT deleted allele, no FLPe allele, and villin hemizygous allele by PCR genotyping (Supplementary **Figure S1A**). We examined IECs and multiple tissues from IEC-Sam68 cKO mice (male/female 6-8 weeks old) and confirmed the absence of Sam68 specifically in IECs and not in other tissues (Supplementary **Figure S1B and C**). We also analyzed non-IEC cells isolated from EDTA-stripped epithelium (enriched for stromal cells, fibroblasts, and hematopoietic cells) and confirmed intact Sam68 expression, validating efficient and specific deletion of Sam68 in IECs (Supplementary **Figure S1D**). After validating IEC-specific Sam68 deletion, to examine whether Sam68 deficiency in IECs affects major cell populations of hematopoietic origin, we analyzed lymphoid and myeloid cells from 6-10 weeks old WT and IEC-Sam68 cKO mice. We did not observe significant differences in proportions of CD4^+^ or CD8^+^ single-positive, CD4^+^ CD8^+^ double-positive, or T-cell receptor (TCR) β or γδ-positive T-cell populations in the thymus (Supplementary **Figure S1E and F**). Furthermore, no differences were found in the percentages of CD4+, CD8+ αβT cells; CD19+ B cells; CD11b^+^ and/or CD11c^+^ myeloid/dendritic cells; GR1 myeloid cells; NK cells or β or γδTCR-positive T cells; in the spleen (Supplementary **Figure S1G and H**). These results show that the development of these major hematopoietic subsets is not altered in the absence of IEC-specific Sam68. We also examined whether IEC-specific deletion spontaneously impacts colonic architecture using 12- to 16-weeks-old IEC-Sam68 cKO mice and WT controls. The colonic mucosa displayed preserved epithelial integrity, normal crypt architecture, and intact muscular layers, indicating that epithelial Sam68 deletion does not disrupt basal intestinal morphology, and does not cause inflammatory infiltration (Supplementary **Figure S1I**). These results show that IEC-specific deletion of Sam68 has no significant effects on basal colon structure.

**Figure 1.**
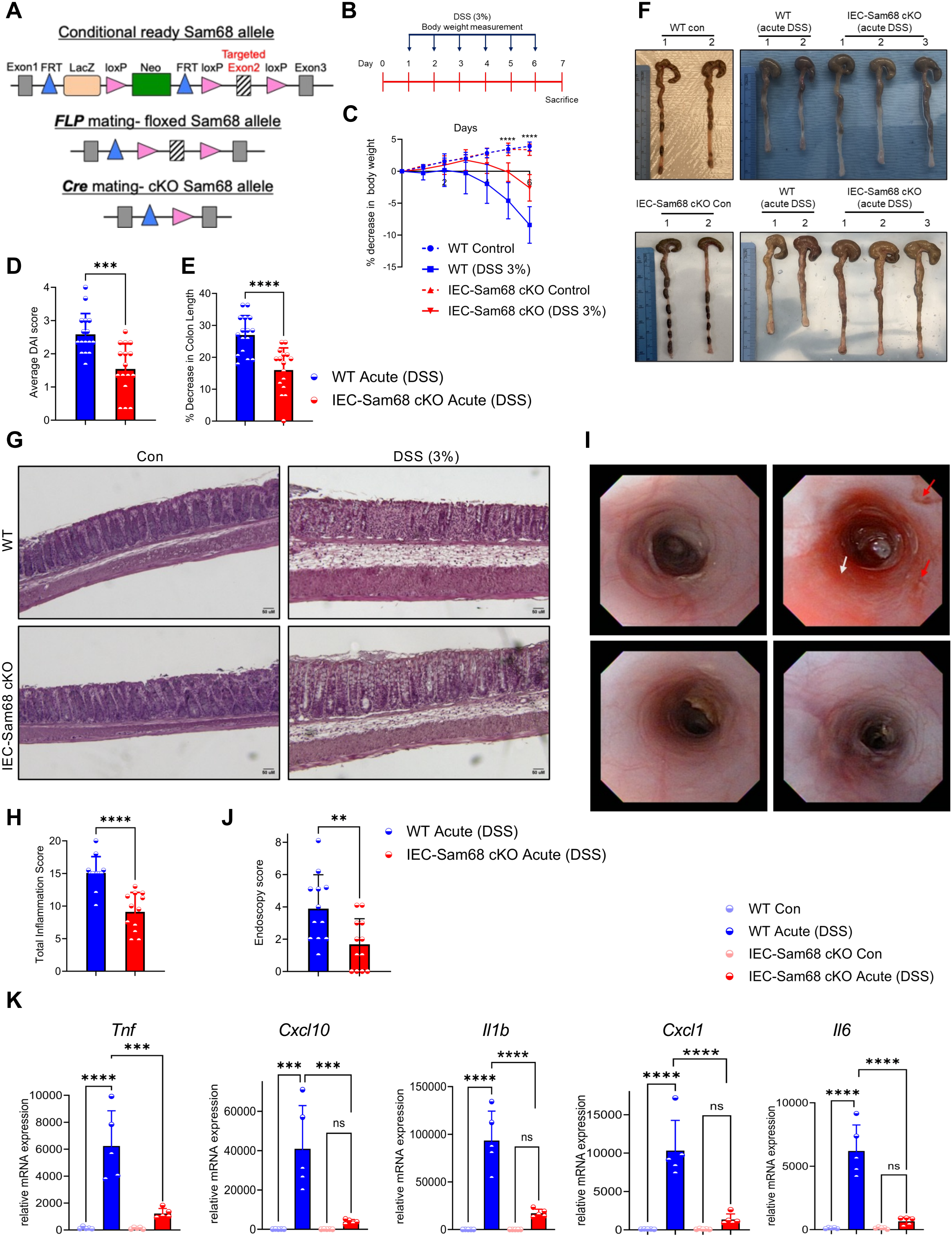
IEC-Sam68 cKO mice exhibit resistant to DSS-induced acute intestinal inflammation. **(A)** Schematic representation of the IEC-Sam68 cKO mice generation; **(B)** Schematic of DSS induced acute intestinal inflammation. WT and IEC-Sam68 cKO littermate mice were supplemented with 3% DSS in their drinking water for 6 days and sacrificed on day 7. **(C) %** Body weight decrease during DSS treatment; **(D)** Average DAI score; **(E)** % decrease in colon length compared to non-DSS treated controls; **(F)** Representative image of full colons harvested at end of the experiment; **(G)** Representative images of H&E-stained distal colon sections (scale bars 50um); **(H)** Total inflammation score (Histopathological evaluation); **(I)** representative colon endoscopic images of WT and IEC-Sam68 cKO mice; **(J)** Total inflammation score (endoscopy); **(K)** Pro-inflammatory and tight junction gene expressions; Data is expressed as mean ± SEM (ordinary one-way ANOVA, multiple comparisons). \**p* < 0.05, \*\**p* < 0.01, \*\*\**p* < 0.001, \*\*\*\**p* < 0.0001.

### IEC-specific Sam68 deficiency protects against DSS-Induced acute intestinal inflammation

We generated IEC-Sam68 cKO mice **(Figure 1A**, Supplementary results, **Figure S1A-I)** and studied the epithelial-intrinsic role of Sam68 in acute intestinal inflammation. WT and IEC-Sam68 cKO mice were administered 3% DSS in drinking water for 6 days and euthanized on day 7 (**Figure 1B**). Vehicle-treated mice maintained stable body weight throughout the study **(Figure 1C)**. Both WT and IEC-Sam68 cKO mice treated with DSS developed weight loss; however, the magnitude of weight loss (**Figure 1C** and Supplementary **Figure S2A**), stool consistency (Supplementary **Figure S2B**) and rectal bleeding (Supplementary **Figure S2C**) were all less severe in IEC-Sam68 cKO mice compared to WT controls following DSS. The cumulative disease activity index (DAI) (**Figure 1D**) further confirmed that IEC-Sam68 cKO mice experienced a milder disease course. On day 7, following euthanasia, colons were excised for histopathological evaluation. In alignment with the clinical findings, DSS treated IEC-Sam68 cKO mice had significantly longer colons compared to DSS-treated WT controls (**Figure 1E and F**), indicating less severe tissue damage. Vehicle-treated mice maintained normal colon lengths. In WT mice, DSS treatment caused severe intestinal damage, including extensive crypt loss and heavy immune cell infiltration. However, IEC-Sam68 cKO mice were significantly protected from this damage (**Figure 1G**), displaying preserved epithelial integrity and lower cumulative histological inflammation scores (**Figure 1H**).

To visualize DSS-induced epithelial damage *in vivo*, we performed endoscopic analysis on the distal colons of experimental mice. We found prominent mucosal ulceration with increased mucosal inflammation, extensive bleeding (red arrow), thickening of the intestinal wall, reduced vascular pattern visibility (white arrow), and surface erosions in WT mice, while IEC-Sam68 cKO mice showed markedly attenuated mucosal damage (**Figure 1I**). Quantitative analysis of the endoscopic images demonstrated significantly higher endoscopic scores in WT mice compared to IEC-Sam68 cKO mice after DSS administration (**Figure 1J**). We also assessed NF-ĸB-dependent inflammatory gene expression in full thickness colon tissues from control and DSS-treated WT and IEC-Sam68 cKO mice. DSS-induced upregulation of *Tnf, Cxcl10, Il1b, Cxcl1, and Il6* was markedly attenuated in IEC-Sam68 cKO mice compared with WT mice (**Figure 1K**).

### Epithelial Sam68 drives claudin-2-dependent barrier dysfunction

Disruption of the TJs compromises barrier function and increases intestinal permeability thus promoting mucosal inflammation contributing to leak-flux diarrhea, a common clinical manifestation of feature of UC.^26,27^ Given the colonic histopathology observed in IEC-Sam68 cKO mice, we hypothesized that those improvements would translate to functional barrier protection as well, in addition to suppressed inflammation. To study this, we performed an in vivo FITC-dextran intestinal permeability assay (Schematic workflow **Figure 2A**) in an independent DSS-treated cohort that exhibited the expected body-weight loss (**Figure 2B**) consistent with our previous observations (**Figure 1B**), confirming successful establishment of the experimental conditions prior to permeability measurements. WT mice showed substantially higher intestinal permeability compared to IEC-Sam68 cKO mice, as indicated by increased plasma fluorescence intensity of FITC-Dextran post gavage, suggesting that absence of Sam68 in IEC improves gut barrier function (**Figure 2C**). Examination of TJ protein expression by immunofluorescence showed increased claudin-2 expression in colon sections of DSS-treated WT mice compared to IEC-Sam68 cKO mice, with no significant differences in claudin-1, ZO-1, and occludin expression (**Figure 2D and E**).

**Figure 2.**
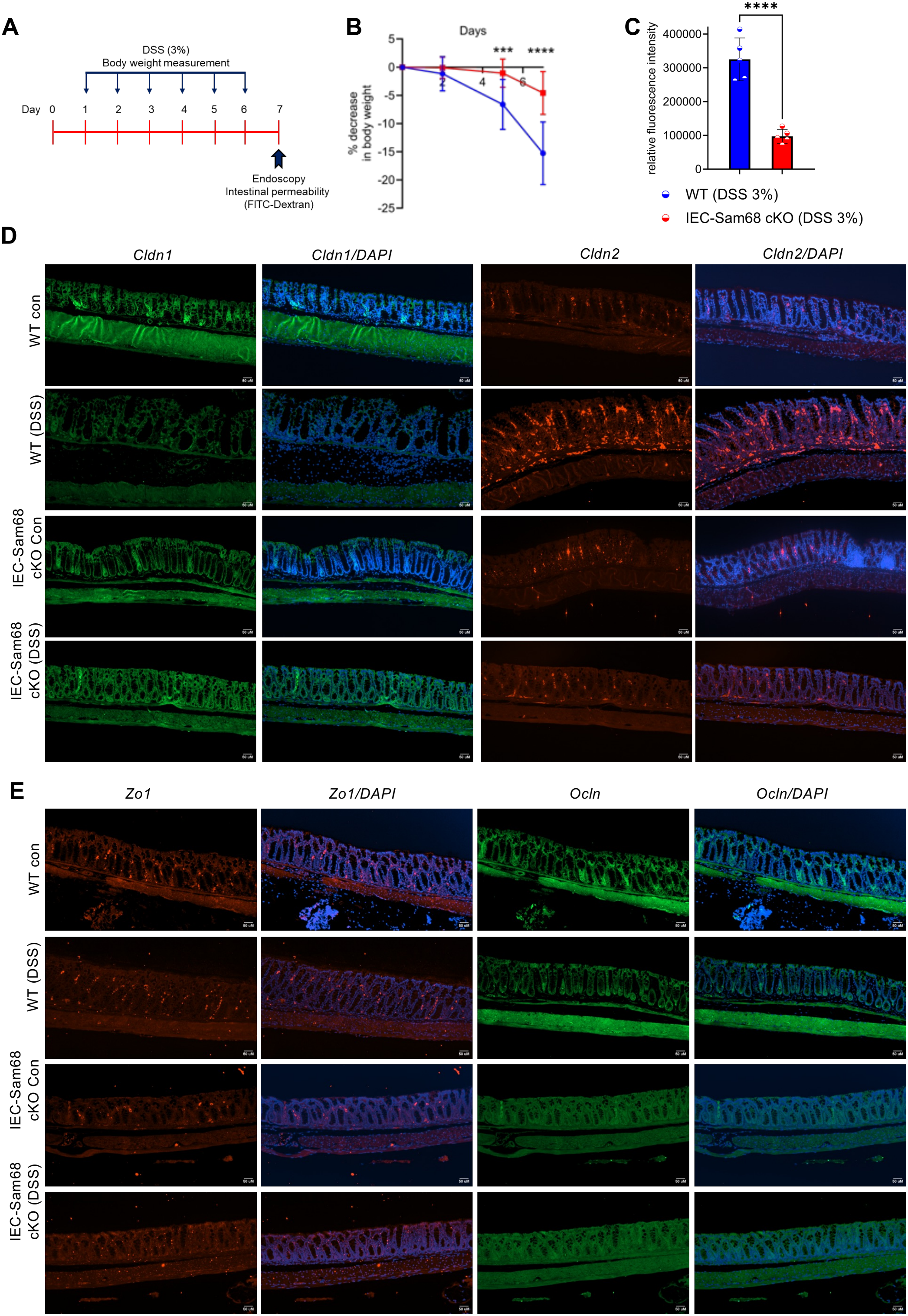
IEC-Sam68 cKO mice are protected from DSS induced increased intestinal permeability. **(A)** Schematic of DSS induced acute intestinal inflammation and **%** Body weight decrease during DSS treatment. WT and IEC-Sam68 cKO littermate mice were supplemented with 3% DSS in their drinking water for 6 days and subjected to intestinal permeability on day 7, **(B)** Intestinal permeability in WT and IEC-Sam68 cKO mice was determined by FITC-dextran. Mice were administered with DSS (3%) for 6 days and on 7^th^ day, FITC-dextran was administered by oral gavage. FITC concentration in the serum was measured by spectrofluorometer; **(C)** Immunofluorescence staining of distal colon for claudin-1 (green), claudin-2 (red) and nuclei (DAPI/blue); **(D)** Immunofluorescence staining of distal colon for ZO-1 (red), occludin (green) and nuclei (DAPI/blue). (scale bar 50um). Data is presented as mean ± SEM. Statistical significance was determined using an unpaired two-tailed Student’s t-test or a nonparametric test, as appropriate. \**p* < 0.05, \*\**p* < 0.01, \*\*\**p* < 0.001, \*\*\*\**p* < 0.0001

### IEC-Sam68 cKO mice exhibit reduced chronic DSS-Induced intestinal inflammation

To evaluate the role of Sam68 in the relapsing-remitting disease course and histopathological features associated with chronic intestinal inflammation, we employed multi-cycle DSS-induced injury and repair model (**Figure 3A**). IEC-Sam68 cKO mice exhibited significantly less body weight loss during the first DSS cycle (**Figure 3B**). However, no significant differences were observed in weight loss (**Figure 3B**), DAI scores (**Figure 3C**) and percentage decrease in colon length (**Figure 3D**) between WT and IEC-Sam68 cKO mice during the second and third DSS cycles. Despite this similarity in clinical indicators, histopathological evaluation of colons post-DSS treatment demonstrated that IEC-Sam68 cKO mice had lower total inflammatory scores compared to WT controls (**Figure 3E and F**). To further validate and visualize these differences in vivo, we performed endoscopic imaging of distal colons, which revealed increased mucosal inflammation, thickening of the intestinal wall, and reduced visibility of the vasculature (white arrow) and surface erosion (blue arrow) in WT chronic colitis mice (**Figure 3G, left**). In contrast, IEC-Sam68 cKO mice displayed substantially less mucosal damage (**Figure 3G, right**) and quantitative analysis of the endoscopic images showed significantly lower endoscopic scores (**Figure 3H**). Consistent with the improved histological outcomes observed in IEC-Sam68 cKO mice following chronic DSS exposure, claudin-2 expression was markedly reduced in the colonic epithelium compared with WT mice **(Figure 3I)**. These findings suggest that epithelial Sam68 promotes inflammation-associated claudin-2 expression and barrier disruption. Analysis of inflammatory gene expression in distal colon tissues showed that, unlike in the acute model, expression levels of key pro-inflammatory genes (*Tnf, Cxcl10, Il1b, Cxcl1, and Il6*) were not significantly different between WT and IEC-Sam68 cKO mice during chronic DSS treatment (Supplemental **Figure S3**).

**Figure 3.**
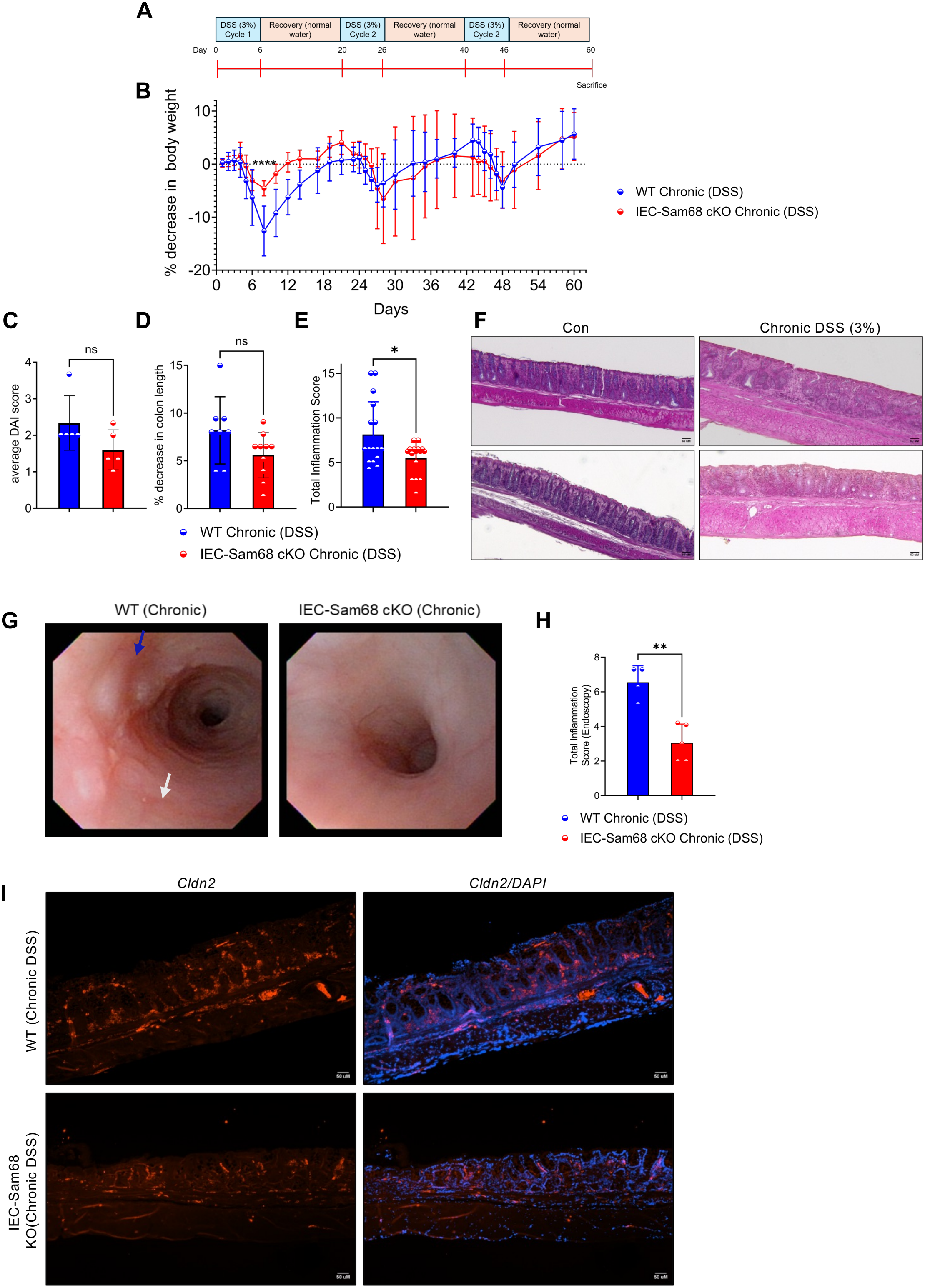
IEC-Sam68 cKO mice are protected from DSS induced chronic intestinal inflammation – histopathological and endoscopic evaluation. **(A)** Schematic of DSS induced chronic intestinal inflammation. WT and IEC-Sam68 cKO mice are supplemented with cyclical administration of DSS (3%) in drinking water, alternating with periods of regular water (washout) for 3 cycles (DSS 6 days, and regular water 14 days). **(B)** % decrease in body weight; **(C)** average DAI score; **(D)** % decrease in colon length; **(E)** total inflammation score (histopathological evaluation); **(F)** Representative images of H&E-stained distal colon sections (scale bars 200um); **(G)** representative colon endoscopic images of WT and IEC-Sam68 cKO mice; **(H)** Total inflammation score (endoscopy); **(I)** Immunofluorescence staining of distal colon for claudin-2 (red) and nuclei (DAPI/blue); **(B-E and H)** Data are presented as mean ± SEM. Statistical significance was determined using an unpaired two-tailed Student’s t-test or a nonparametric test, as appropriate. \**p* < 0.05, \*\**p* < 0.01, \*\*\**p* < 0.001, \*\*\*\**p* < 0.0001

### Sam68 expression in T cells is dispensable for experimental colitis

Given the involvement of Sam68 in T cell receptor signaling and the regulation of CD25 expression,^28^ we examined the contribution of T cell-intrinsic Sam68 to experimental colitis by performing the T cell transfer model of colitis using immune deficient *Rag2*^-/-^ mice. We purified CD4^+^CD45RB^high^ T cells from either WT or global Sam68 KO donor mice and transferred them to sex-matched *Rag2*^-/-^ mice via i.p. injection, as previously described.^29^ Successful engraftment and expansion of the transferred donor T cells were confirmed by flow cytometry (Supplementary **Figure S4A**) and both groups of mice showed significant body weight loss indicating disease development (Supplementary **Figure S4B**). Similar to the whole bone marrow transfer study,^17^ we found no significant differences in colitis induction in either recipients of WT or Sam68 KO CD4^+^CD45RB^hi^ T cells. Both groups showed comparable disease activity post-transplantation, in terms of stool consistency (Supplementary **Figure S4C**), presence of bloody stool (Supplementary **Figure S4D**), DAI (Supplementary **Figure S4E**), and percentage decrease in colon length (Supplementary **Figure S4F**). Histopathological evaluation of the colon sections of both recipients showed similar total inflammation score (TIS) with increased immune cell infiltration, crypt distortion, goblet cell depletion, and epithelial injury (Supplementary **Figure S4G**), while control mice showed intact epithelium (Supplementary **Figure S4H**). Consistent with clinical parameters and histopathological TIS scores, both recipient groups showed similar colonic proinflammatory gene expression (Supplementary **Figure S4I**). These findings indicate that Sam68 expression in T cells is dispensable for the induction of intestinal inflammation.

### TNF^ΔARE^/IEC-Sam68 cKO mice are protected from TNF induced colon inflammation

To determine whether the protective effect of epithelial Sam68 deletion extends in a translationally relevant model of intestinal inflammation, we generated TNF^ΔARE^/IEC-Sam68 cKO mice. TNF^ΔARE^ animals have a genetic deletion in the AU-rich elements (ARE) located in the 3’ untranslated region of TNF mRNA transcripts, which increases TNF mRNA stability and overproduction of the translated protein.^30^ The TNF^ΔARE^ mouse is broadly recognized as a model of Crohn’s like ileitis, and they also develop colitis symptoms, characterized by a mixed (active and chronic) transmural inflammatory infiltrate.^31–33^ TNF has a critical role in the pathophysiology of IBD and it is the primary therapeutic target of several biologic agents used in clinical practice.^32–36^ We and others have shown that Sam68 act as a cytoplasmic signaling adaptor in TNF signaling and a nuclear regulator of gene expression.^16,21^ Therefore, TNF^ΔARE^/IEC-Sam68 cKO mice are expected to reveal whether epithelial Sam68 contributes to TNF-mediated inflammation and barrier dysfunction under spontaneous, chronic, cytokine-driven intestinal inflammation.

First, we confirmed successful deletion of Sam68 in IEC by assessing Sam68 protein expression in IECs isolated from the colons of TNF^ΔARE^ and TNF^ΔARE^/IEC-Sam68 cKO mice (**Figure 4A**). We then studied TNF-dependent intestinal inflammation in 16-20 weeks old age-matched male and female TNF^ΔARE^ and TNF^ΔARE^/IEC-Sam68 cKO mice. Histopathological analysis of H&E-stained colonic tissues from TNF^ΔARE^ mice revealed architectural distortion consistent with chronic TNF-driven inflammation. Crypts appeared elongated and irregular, with mild heterogeneity in crypt width suggestive of regenerative hyperplasia (**Figure 4B**). The crypt epithelium displayed increased nuclear density and mild nuclear hyperchromatic, indicative of heightened epithelial turnover. Goblet cells were reduced and patchily distributed, and the lamina propria was modestly expanded with increased cellularity, consistent with low-grade inflammatory infiltration. Collectively, these features reflect early but sustained mucosal injury and compensatory epithelial proliferation characteristic of TNF-mediated pathology (**Figure 4B**). In contrast, TNF^ΔARE^/IEC-Sam68 cKO mice exhibited markedly preserved mucosal architecture. Crypts were uniformly shaped, tightly packed, and vertically aligned from base to lumen, closely resembling near-normal epithelial organization (**Figure 4B**). Nuclear spacing within the epithelium was more uniform, without evident nuclear crowding. Goblet cells were evenly distributed and morphologically prominent, indicating restoration of secretory lineage integrity (**Figure 4B**). Furthermore, the lamina propria appeared comparatively compact, with reduced expansion and inflammatory cellularity. Cumulative histological scoring confirmed that TNF^ΔARE^/IEC-Sam68 cKO mice displayed significantly lower total inflammation scores compared to TNF^ΔARE^ (**Figure 4C**). These findings demonstrate that epithelial-specific Sam68 deletion preserves epithelial integrity under chronic TNF overexpression.

**Figure 4.**
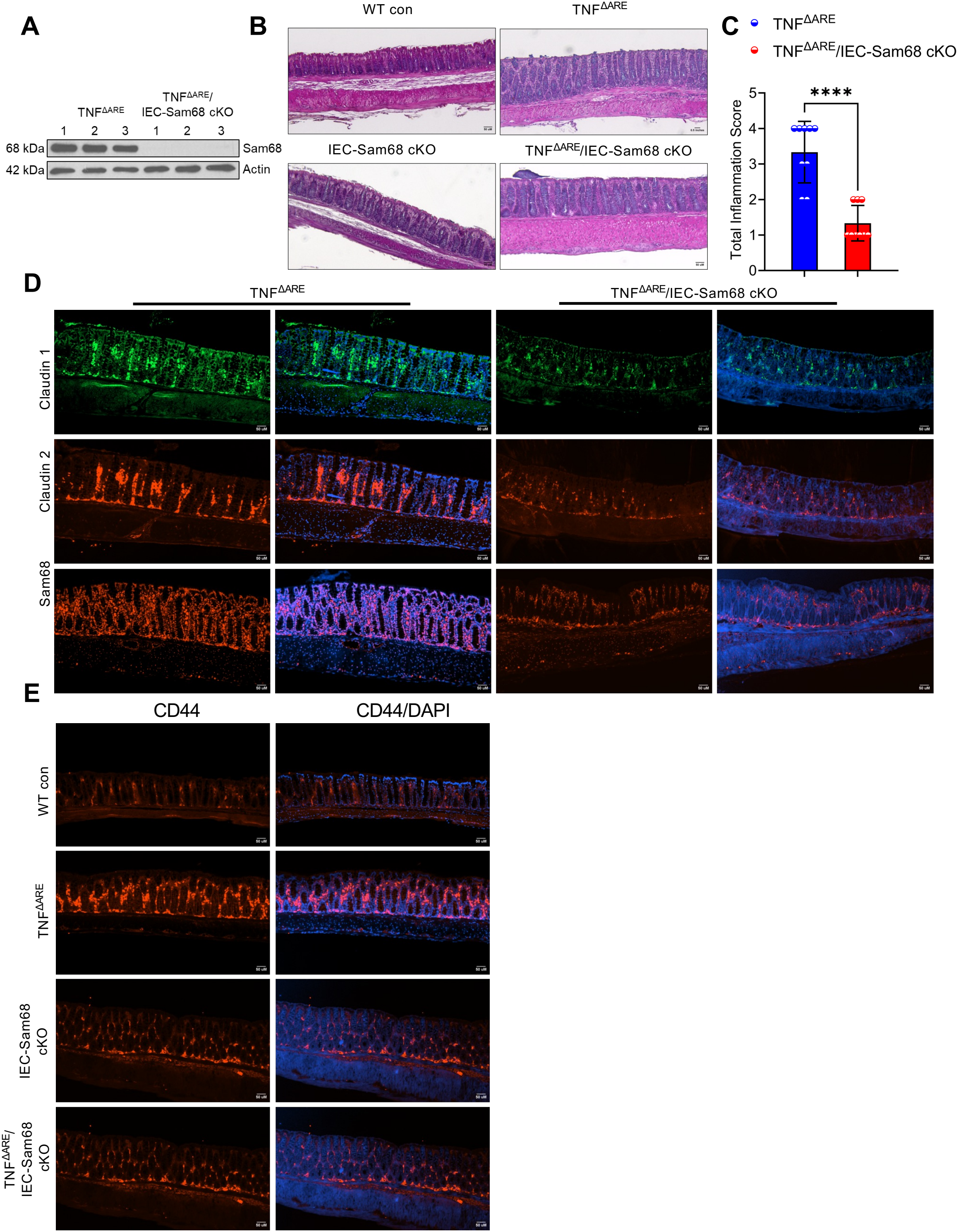
Reduced intestinal inflammation and epithelial junctional alterations in TNF^ΔARE^/IEC-Sam68 cKO mice. **(A)** IECs were isolated from three individual TNF^ΔARE^ and TNF^ΔARE^/IEC-Sam68 cKO and Sam68 expression was assessed to confirm efficient deletion in IECs. Each sample represents an individual mouse (n=3 per group); **(B)** Representative H&E-stained images of distal colon; **(C)** Histological total inflammation score; **(D)** Immunofluorescence staining of distal colon for claudin-1 (green), claudin-2 (red), Sam68 (red) and nuclei (DAPI/blue; **(E)** Immunofluorescence staining of distal colon for CD44. Data are presented as mean ± SEM. Statistical significance was determined using an unpaired two-tailed Student’s t-test or a nonparametric test, as appropriate. \**p* < 0.05, \*\**p* < 0.01, \*\*\**p* < 0.001, \*\*\*\**p* < 0.0001.

Since we observed increased intestinal permeability and claudin-2 upregulation in WT mice upon DSS treatment (**Figure 3**), we were intrigued to evaluate whether TNF^ΔARE^ mice exhibited any signs of barrier dysfunction. We performed immunofluorescence staining for claudin-1 (sealing TJ) and claudin-2 (pore forming TJ) and found both TJ proteins were significantly upregulated in TNF^ΔARE^ mice colons compared to control mice, with significantly attenuated expression in TNF^ΔARE^/IEC-Sam68 cKO mice (**Figure 4D**). TNF^ΔARE^ mice also showed upregulated Sam68 expression (**Figure 4D**), similar to its upregulation in the colonic epithelium of patients with active UC.^17^ Furthermore, claudin-2 upregulation in TNF^ΔARE^ mice is consistent with our DSS induced colitis model suggesting a potential role of epithelial Sam68 in inflammation-induced, TNF mediated transcriptional or post-transcriptional regulation of claudin-2 expression.

We examined whether this TNF-driven claudin-2 upregulation and associated barrier dysfunction were accompanied by epithelial remodeling, as assessed by CD44 expression. CD44 serves not only as a marker of epithelial remodeling but also contributes to tissue repair during intestinal inflammation. Previous studies have shown that TNF signaling induces CD44 expression in epithelial cells as part of regenerative responses associated with crypt hyperplasia.^39,40^ Accordingly, immunofluorescence staining of colon sections demonstrated increased CD44 expression in TNF^ΔARE^ mice, whereas this induction was markedly attenuated in TNF^ΔARE^/IEC-Sam68 cKO mice (**Figure 4E**), suggesting that epithelial Sam68 contributes to TNF-driven epithelial remodeling in vivo. Collectively, these data suggest a model in which epithelial Sam68 may act to amplify TNF-induced NF-ĸB signaling, potentially promoting claudin-2 transcription, as well as epithelial stress-associated claudin-1 induction and CD44 expression.^41^

### RNA-Seq reveals a dampened TNF-induced inflammatory signaling in IEC-Sam68 cKO colon organoids

To gain further insight into the role of Sam68 in TNF-induced intestinal inflammation, we generated colonic epithelial organoids from WT and IEC-Sam68 cKO mice and performed RNA sequencing. First, we confirmed the absence of Sam68 in organoids derived from IEC-Sam68 cKO mice by Western blotting (**Figure 5A**). WT and IEC-Sam68 cKO-derived organoids were stimulated with TNF and RNA sequencing was performed. We observed that both WT and IEC-Sam68 cKO-derived organoids exhibited a similar number of upregulated genes following TNF stimulation, with 313 and 312 genes induced, respectively (**Figure 5B and C**). KEGG pathway enrichment analysis revealed a largely shared transcriptional response characterized by enrichment of multiple inflammatory pathways, including *Tnf, NF-κB, Il17*, *NOD*-like receptor, and Toll-like receptor signaling (**Figure 5D and E**). However, examination of the most differentially expressed genes demonstrated that expression of inflammatory genes were substantially lower in IEC-Sam68 cKO organoids compared to the WT organoids (**Figure 5F**), suggesting that loss of epithelial Sam68 dampens the transcriptional response to TNF. To further evaluate the impact of Sam68 deficiency on inflammatory pathway activation, we performed gene set variation analysis (GSVA) using Hallmark inflammatory gene sets, including IL6-JAK-STAT3 signaling, inflammatory response, apoptosis, and TNF signaling via NF-κB. While both genotypes displayed enrichment of these pathways following TNF stimulation, WT-derived organoids consistently exhibited a greater degree of enrichment than IEC-Sam68 cKO organoids (**Figure 5G**). Importantly, quantitative PCR analysis of selected inflammatory genes, including *Tnf* (**Figure 5H**) and *Cxcl10* (**Figure 5I**), independently validated the RNA sequencing findings and confirmed reduced inflammatory gene induction in IEC-Sam68 cKO organoids following TNF stimulation.

**Figure 5.**
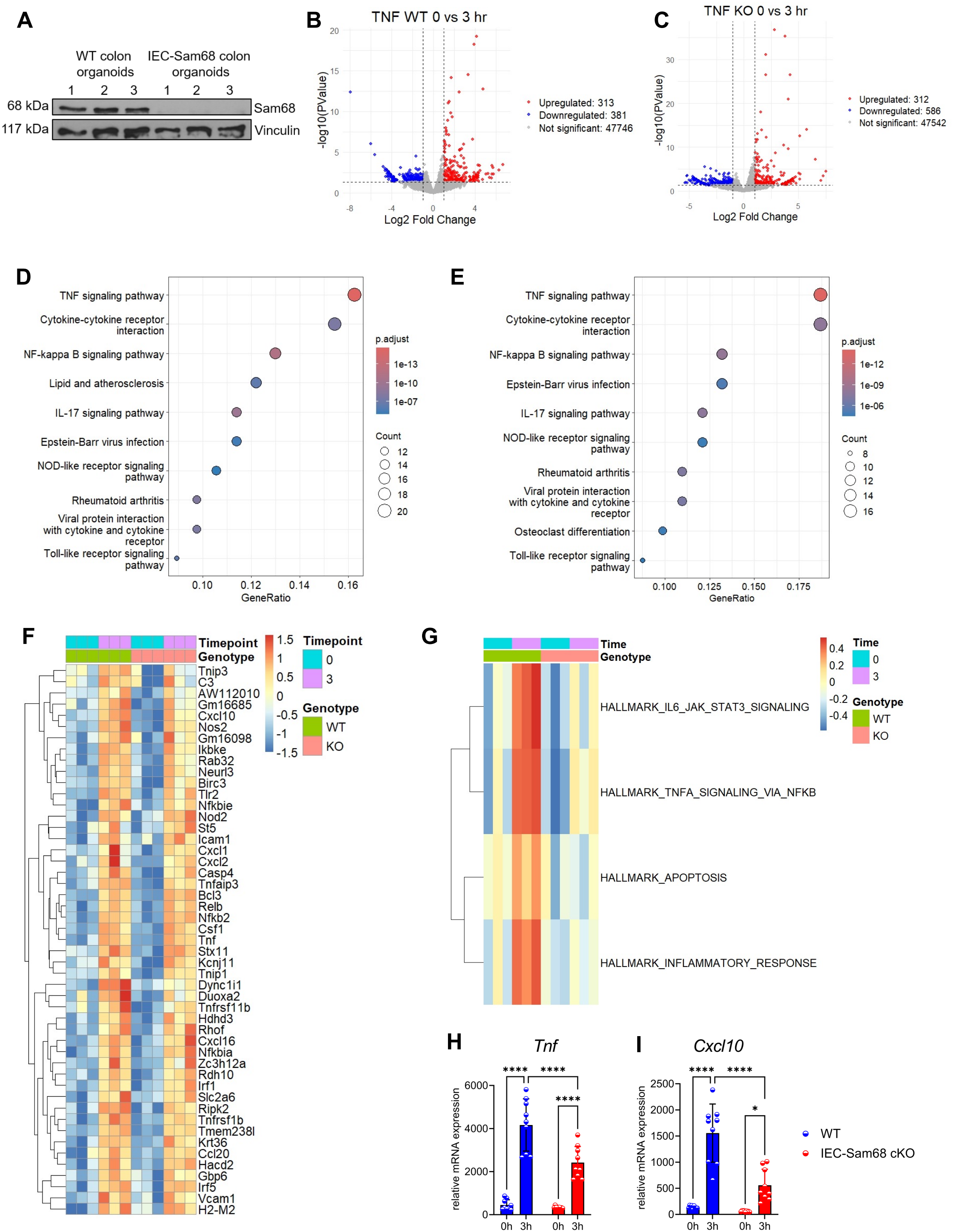
IEC-Sam68 deficiency attenuates the TNF-induced inflammatory transcriptional program in intestinal organoids. (A) Validation of IEC-specific Sam68 deletion in intestinal organoids. Colonic organoids were generated from WT and IEC-specific Sam68 cKO mice and Sam68 expression was assessed by Western blotting (n=3 mice per genotype) (**B-C**) Volcano plots showing differentially expressed genes following 3h TNF stimulation in WT (**B**) and IEC-Sam68 cKO organoids **(C)** compared with their respective untreated controls. Significantly upregulated genes are shown in red, downregulated genes in blue, and non-significant genes in gray. Vertical dashed lines indicate the fold-change threshold, and the horizontal dashed line represents the significance cutoff; **(D-E)** KEGG pathway enrichment analysis of significantly differentially expressed genes from TNF-treated WT **(D)** and IEC-Sam68 cKO organoids **(E)** cells. Dot size represents the number of enriched genes, while dot color indicates the adjusted P value. TNF signaling, NF-κB signaling, cytokine-cytokine receptor interaction, IL-17 signaling, and innate immune signaling pathways were among the most significantly enriched pathways; **(F)** Heatmap showing the expression profiles of representative inflammatory and NF-κB target genes following TNF stimulation in WT and IEC-Sam68 cKO organoids. Samples are annotated by genotype and treatment time point; **(G)** Gene Set Enrichment Analysis heatmap illustrating enrichment of hallmark inflammatory pathways, including TNFα signaling via NF-κB, inflammatory response, IL6-JAK-STAT3 signaling, and apoptosis, across WT and IEC-Sam68 cKO organoids following TNF stimulation; **(H-I)** Validation of representative TNF-responsive genes by quantitative RT-PCR. Data is expressed as mean ± SEM (ordinary one-way ANOVA, multiple comparisons). \**p* < 0.05, \*\**p* < 0.01, \*\*\**p* < 0.001, \*\*\*\**p* < 0.0001.

### Sam68 is required for TNF-induced NF-ĸB-dependent *CLDN2* transcription

Pro-inflammatory cytokines, such as TNF, induce claudin-2 expression, implicating inflammatory signaling pathways in TJ remodeling.^42^ Our results show that Sam68 is required for claudin-2 expression at TJs and epithelial barrier regulation in DSS treated WT mice and in TNF^ΔARE^ mice (**Figure 2-4**). To delineate the molecular mechanism involving Sam68 in TJ protein expression, we studied DSS and TNF induced CLDN2 expression using HT29 cells. Cells were exposed to DSS (1.5%) for 0, 2, 4, and 6h and TNF (100 ng/ml) for 0, 1, and 3h and CLDN2 expression was assessed by Western blotting. DSS treatment (**Figure 6A**), and TNF stimulation (**Figure 6B**), significantly increased CLDN2 protein levels in WT cells, not in Sam68 KO cells, further confirming that Sam68 is required for DSS- and TNF-induced CLDN2 expression. Notably, Sam68 protein levels were also substantially elevated following DSS and TNF treatment in WT cells (**Figure 6A and B**), consistent with the increased Sam68 and CLDN2 expression observed in TNF^ΔARE^ mice colons (**Figure 4D**). Quantitative analysis of transcription showed both *CLDN2* and *TNF* itself, were significantly induced in WT cells following TNF stimulation, with no substantial increases in Sam68 KO cells (**Figure 6C**), suggesting that Sam68 is a critical mediator of inflammation-dependent *CLDN2* at the transcriptional level.

**Figure 6.**
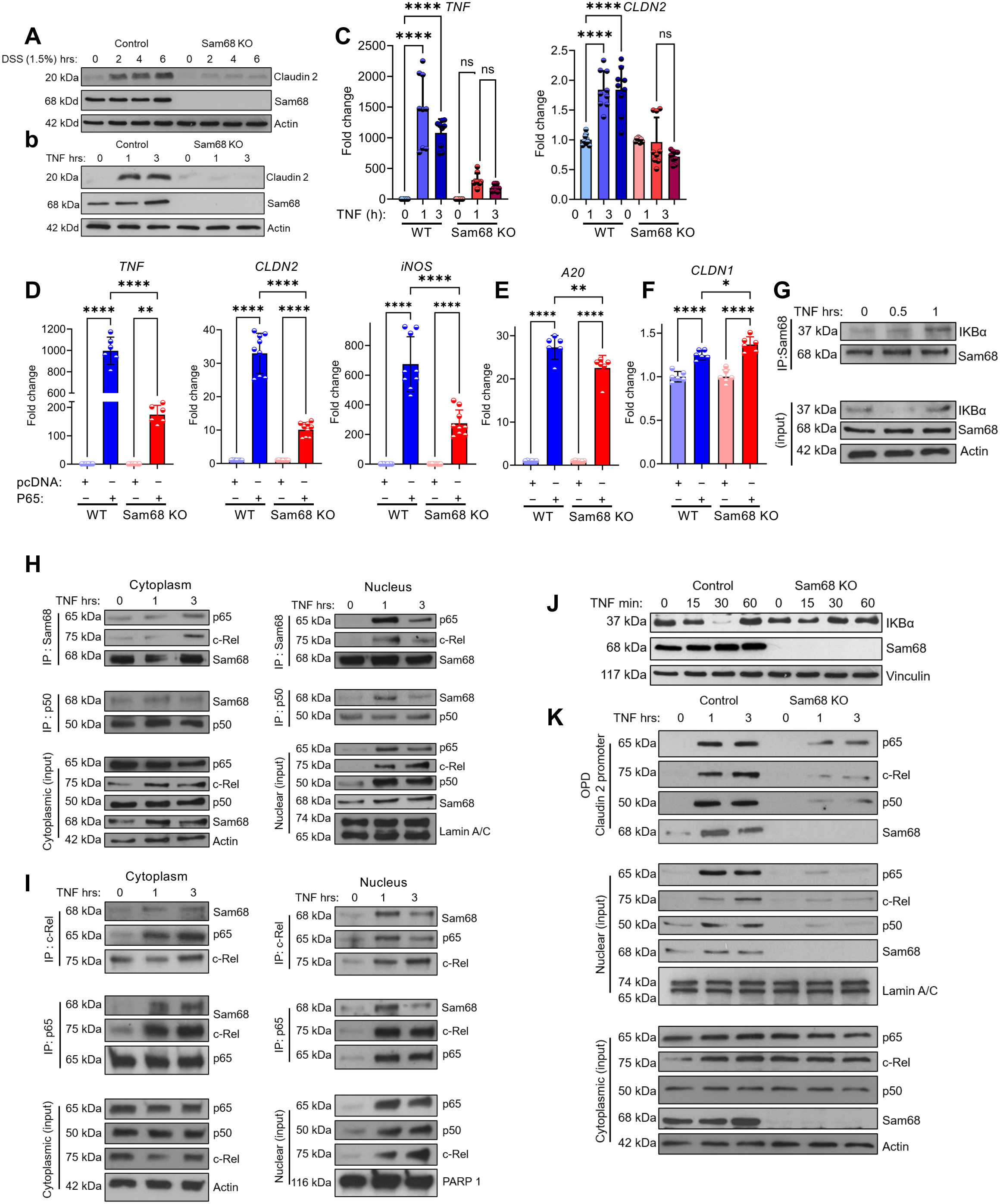
Sam68 mediates TNF-induced NF-κB-dependent claudin-2 transcription. WT and Sam68 KO HT29 cells were treated with DSS (1.5%) **(A)** and TNF (100ng) **(B)** for the indicated time points. Total lysates were analyzed by western blotting for claudin-2, Sam68 expression. Actin was used as a loading control; **(C)** WT and Sam68 KO HT29 cells were stimulated with TNF (100ng) for indicated time points. *TNF* and *CLDN2* gene expression were determined by quantitative real-time PCR; **(D-F)** WT and Sam68 KO cells were transfected with a p65 expression vector or empty vector control. *TNF*, *CLDN2*, *NOS2* gene expression **(D),** A20 gene expression **(E),** and *CLDN1* gene expression **(F)** were quantified by quantitative real-time PCR; **(G)** Whole cell lysate subjected to immunoprecipitation (IP) with an anti-Sam68 antibody (top panel), and lysate input for the amounts of respective proteins in each sample (bottom panel) were analyzed by western blotting (IB) with antibodies against indicated proteins. Actin was used as loading control; **(H)** Nuclear and cytoplasmic extracts subjected to immunoprecipitation (IP) with an anti-Sam68 antibody (top panels), anti-p50 antibody (middle panels) and lysate input for the amounts of respective proteins in each sample (bottom panels) were analyzed by western blotting (IB) with antibodies against indicated proteins. Lamin A/C and actin were used as loading controls; **(I)** Nuclear and cytoplasmic extracts subjected to immunoprecipitation (IP) with an anti-c-Rel antibody (top panels), anti-p65 antibody (middle panels) and lysate input for the amounts of respective proteins in each sample (bottom panels) were analyzed by western blotting (IB) with antibodies against indicated proteins. PARP 1 and actin were used as loading controls; **(J)** WT and Sam68 KO HT29 cells were stimulated with TNF (100ng) for indicated time points and total lysates were immunoblotted with anti-IκBα antibody, anti-Sam68 antibody, and Vinculin was used as loading control; **(K)** 140 µg of the nuclear fractions were utilized in a pull-down assay using biotinylated claudin-2 promoter oligonucleotide (top panel), cytoplasmic and nuclear lysate input for the amounts of respective proteins in each sample (bottom panels) were analyzed by western blotting (IB) with antibodies against indicated proteins. (**l**) proposed signaling model of Sam68-mediated regulation of TNF signaling-induced *CLDN2* transcription. TNF stimulation activates TNFR signaling, leading to IκBα phosphorylation and activation of the NF-κB subunits p65, p50, and c-Rel. Sam68 associates with these NF-κB transcription factors and promotes their recruitment and/or transcriptional activity at the *CLDN2* promoter, resulting in enhanced *CLDN2* gene transcription. (A-B, G-K) Data is representative of three independent experiments. (C-F) Data is expressed as mean ± SEM (ordinary one-way ANOVA, multiple comparisons). *p < 0.05, **p < 0.01, ***p < 0.001, ****p < 0.0001.

To study whether a direct link exists between Sam68 and NF-ĸB in *CLDN2* transcription, we overexpressed the NF-ĸB subunit p65 in both WT and Sam68 KO HT29 cells. In WT cells, p65 overexpression significantly enhanced *TNF*, *CLDN2* and *iNOS* transcription, which were greatly compromised in Sam68 KO cells (**Figure 6D**). Interestingly, A20 was only modestly decreased in Sam68 KO cells, suggesting that p65 overexpression-induced A20 transcription depends only partially on Sam68 (**Figure 6E**). p65 overexpression had only a minimal effect on *CLDN1* transcription in both WT and Sam68 KO cells (**Figure 6F**), showing selectivity of p65 mediated *CLDN2* expression.

To further delineate molecular mechanisms involving Sam68 mediated p65-dependent *CLDN2* induction, we performed co-immunoprecipitation assays to assess whether Sam68 participates in forming NF-ĸB transcriptional complexes (Schematic workflow, Supplementary **Figure S5A**). Interaction of Sam68 with the cytoplasmic IĸBα-NF-ĸB complex was assessed by Sam68 immunoprecipitation following TNF stimulation at 0, 30 min, and 1h. We found binding at the basal state, as well as increased association of Sam68 with IĸBα at 1h, when IĸBα is resynthesized (**Figure 6G**), suggesting that Sam68 is part of IĸBα-NF-ĸB complex. Next, we examined Sam68’s interactions with p65 and c-Rel subunits in both cytoplasmic and nuclear fractions at 0, 1 and 3h. Sam68 showed a modest basal association and an inducible enhanced association with the canonical NF-ĸB subunits, p65 and c-Rel, following TNF stimulation in both cytoplasmic and nuclear compartments (**Figure 6H, top panel**). We assessed Sam68 and p50 interaction(s) by immunoprecipitating p50 and probing for Sam68 and found association in both cytoplasmic and nuclear compartments (**Figure 6H, middle panel**). We also performed reciprocal immunoprecipitation of c-Rel and p65 and confirmed inducible Sam68 binding to the NF-ĸB complex (**Figure 6I**).

To determine whether Sam68 is part of the NF-ĸB complexes recruited to the *CLDN2* promoter, we performed oligonucleotide pull-down assays using nucleotide probes corresponding to the NF-ĸB binding region in the *CLDN2* promoter (Schematic workflow, Supplementary **Figure S5B**). Consistent with our previous studies,^16,17^ TNF-induced significant IĸBα degradation in WT cells, with minimal degradation in Sam68 deficient cells (**Figure 6J**) demonstrating NF-ĸB pathway activation. TNF-induced significant nuclear translocation of p65, c-Rel, and p50 and their binding to the *CLDN2* promoter in WT cells (**Figure 6K**). Of note, Sam68 showed parallel nuclear translocation with the NF-ĸB subunits and existed in complex with the *CLDN2* promoter bound NF-ĸB subunits. Sam68 deficiency greatly reduced nuclear translocation of NF-ĸB with associated decrease in their binding to the *CLDN2* promoter (**Figure 6K**). The observed binding of Sam68-NF-ĸB complex at the *CLDN2* promoter suggests that Sam68 serve as a scaffold in the TNF-induced NF-ĸB complexes to regulate *CLDN2* and selected inflammatory expression, consequently controlling inflammation-induced barrier dysfunction.

## Discussion

Barrier failure is a defining and clinically consequential feature of UC, yet the epithelial components that convert inflammatory signaling into structural barrier loss have been difficult to separate from the broader inflammatory response they accompany. Here we identify Sam68 as one such component and show that loss of epithelial Sam68 protects from inflammation-associated claudin-2 induction, increased paracellular permeability and mucosal inflammation. That protection converges across chemical, cytokine-driven and lymphocyte-driven injury argues that Sam68 acts on a shared epithelial effector pathway rather than on a feature specific to any one model. Mechanistically, Sam68 is required for TNF-induced nuclear accumulation of NF-κB and associates with p65, c-Rel and p50 at the *CLDN2* promoter, defining a nuclear function for a protein previously characterized as a receptor-proximal signaling adaptor. Together, these data position epithelial Sam68 at the interface between inflammatory signaling and the structural integrity of the epithelium.

Unlike its protective role in acute DSS-induced injury, the loss of Sam68 yielded complex results in chronic DSS models. The chronic DSS model was informative in distinguishing mucosal from systemic disease. IEC-Sam68 cKO mice showed reduced mucosal inflammation by histological and endoscopic scoring after repeated DSS cycles, yet body weight loss and disease activity index were comparable to WT controls. This dissociation may result from cumulative non-epithelial chemical damage and systemic illness over successive cycles, which epithelial Sam68 loss cannot prevent. The persistence of histological and endoscopic benefit under this cumulative insult is the informative result. A further consideration is that Sam68 regulates post-transcriptional processes including mRNA splicing and stability,^18^ and compensatory adjustment of these processes over prolonged inflammation may sustain steady-state transcript abundance as measured by PCR-based assays, such that transcriptional readouts underestimate the functional effect. Interpretation of bulk colon tissue is also limited by cellular heterogeneity, in which immune and stromal signals can obscure epithelium-restricted changes.

Our transcriptional profiling of TNF-stimulated colonic organoids addresses both limitations. In this epithelium-only system, inflammatory gene induction was consistently attenuated without Sam68, and gene set variation analysis showed reduced enrichment of inflammatory programs including TNF signaling via NF-κB, IL6-JAK-STAT3 signaling and apoptosis. The concurrent reduction in apoptotic signaling links Sam68 loss to preserved epithelial viability, a second route to barrier maintenance. These data establish that the attenuated inflammation of IEC-Sam68 cKO mice originates within the epithelium itself. Sam68 is therefore attractive as a target not for the range of pathways it affects but for where and when it is required: epithelium-intrinsic, engaged only under inflammatory stimulation, and leaving baseline barrier function intact. Inhibiting Sam68 might thus attenuate epithelial inflammatory output while avoiding the systemic consequences of global TNF neutralization.^16^

Mechanistically, our study identifies a previously unrecognized transcriptional function of Sam68 in promoting TNF-induced NF-κB-dependent *CLDN2* expression, revealing a novel molecular pathway linking Sam68 to barrier disruption. Gain- and loss-of-function studies place claudin-2 causally upstream of barrier leak and inflammatory susceptibility rather than merely downstream of mucosal injury.^43^ What has remained unresolved is how inflammatory signaling is converted into sustained claudin-2 transcription within the epithelium. Our findings identify Sam68 as a required component of that conversion. Claudin-2 was markedly elevated in inflamed epithelium in both DSS-induced and TNF-driven colitis, and IEC-specific Sam68 deletion attenuated this induction in both models, demonstrating insult-independent, Sam68-dependent claudin-2 expression. The reduction was accompanied by decreased FITC-dextran flux in vivo, indicating that loss of epithelial Sam68 constrains not only claudin-2 expression but the permeability defect that accompanies it.

The TNF^ΔARE^ mouse model is extensively used to study spontaneous ileitis and arthritis and is also reported to develop colitis symptoms.^30^ TNF^ΔARE^ mouse manifested significant colon inflammation in our colony that allowed us to specifically interrogate cytokine-driven colon inflammation, as a complementary model to DSS-induced chemical epithelial injury. Loss of epithelial Sam68 significantly protects TNF^ΔARE^ mice from histologic inflammation and reduces claudin-2 expression, placing Sam68 downstream of TNF in this cascade. Previous reports have identified TNF-induced *CLDN2* transcriptional activation through NF-κB p65.^44^ However, transcriptional activation by NF-κB is highly context dependent and often requires co-regulatory proteins that stabilize promoter occupancy or facilitate chromatin remodeling. Our finding that TNF induces Sam68 association with p65, c-Rel and p50, and that this complex is recruited to the *CLDN2* promoter is consistent with the nuclear role for Sam68 in NF-κB-dependent transcription reported at CD25 in T cells.^28^ Critically, this requirement appears to be gene selective as overexpressed p65 failed to induce *CLDN2, TNF* and *NOS2* in the absence of Sam68, whereas *A20* induction was largely preserved. Sam68 is therefore not required for NF-κB-dependent transcription generally, but for a defined subset of targets that includes *CLDN2*. This establishes a nuclear function for Sam68 in tight junction gene regulation, extending its described roles in RNA processing and signal transduction.^18^

In our experiments, TNF^ΔARE^ mice showed elevated colonic CD44, and epithelial Sam68 deletion reduced this marker of chronic immune activation. Because Sam68 is dispensable in immune cells for colon inflammation, we attribute this reduction to improved barrier integrity rather than a direct lymphocyte effect. While genetic claudin-2 deletion attenuates disease severity,^45,46^ claudin-2 induction is proposed to establish a feed-forward circuit in which increased permeability raises luminal antigen exposure, amplifying TNF and NF-κB signaling^47,48^ sustaining claudin-2 expression. Our data indicate that epithelial Sam68 loss interrupts this circuit at its origin.

Our findings refine current understanding of TJ regulation in intestinal inflammation. Claudin-2 is not merely a downstream marker but a mechanistically regulated effector of disease severity, and Sam68 acts as a transcriptional regulator of TNF/NF-κB signaling at the juncture between inflammation and barrier-disruptive gene expression. That histologic protection dissociates from systemic clinical parameters in chronic disease indicates epithelial NF-κB output can be modulated selectively. Given the central role of TNF in IBD and the success of anti-TNF therapies, epithelial-intrinsic regulators that fine-tune rather than globally suppress TNF responses carry high translational relevance. Targeting Sam68, or its interaction with p65- and c-Rel-containing NF-κB dimers, could reduce pathogenic claudin-2 induction while preserving beneficial TNF functions.

## Acknowledgements

We thank Case Comprehensive Cancer Center Cytometry & Microscopy Shared Resource supported by NIH Grant (1-S10-OD-026841-01A1), and Cancer Center Support Grant (P30 CA043703). RNA-seq research was supported by the Genomics Core Facility of the CWRU School of Medicine. We thank Dr. Alan Levine, Ph.D., for expert advice. We acknowledge support from the Histology/Imaging Core of the Cleveland DDRCC and Dr. Carlo De Salvo, Ph.D., for technical support and discussions. We thank Dr. Joshua T. Centore, Ph.D., for support with the mice genotyping analysis, Dr. Angela Rose Liu, M.D., Ph.D., Dr. Joseph D’Amato Kass., and Corynn N. Appolonia, for helpful discussions and technical advice.

## CRediT Authorship Contributions

Vemana Gowd, PhD (Conceptualization: Lead; Data curation: Lead; Formal analysis: Lead; Investigation: Lead; Methodology: Lead; Validation: Lead; Writing – original draft: Lead; Writing – review & editing: Lead)

Jordan Cress, PhD (Data curation: supporting; Formal analysis: Lead; Investigation: Supporting; Methodology: Supporting, Writing – review & editing: Supporting)

Fan Zhang, PhD (Data curation: Supporting; Investigation: Supporting; Resources: Supporting; Validation: Supporting)

Shrikanth C Basavarajappa, PhD (Methodology: Supporting, Investigation: Supporting)

Luca Martino, PhD (Data curation: Supporting; Formal analysis: Supporting; Resources: Supporting)

David Buchner, PhD (Investigation: Supporting; Resources: Supporting; review & editing: Supporting)

Wendy A Goodman, PhD (Investigation: Supporting; Resources: Supporting; review & editing: Supporting)

Frederic Fiore, PhD (Conceptualization: Supporting; Resources: Supporting)

Fabio Cominelli, MD, PhD (Investigation: Supporting; Methodology: Supporting; Resources: Supporting)

Theresa Pizarro, PhD (Investigation: Supporting; Resources: Supporting; review & editing: Supporting)

Parameswaran Ramakrishnan, PhD (Conceptualization: Lead; Formal analysis: Lead; Funding acquisition: Lead; Investigation: Lead; Resources: Lead; Supervision: Lead; Writing – original draft: Lead; Writing – review & editing: Lead)

## Data availability statement

Data are available in a public, open access repository. The datasets generated during the current study are available in the National Genomics Data Center. All other data supporting the findings of this study are available from the corresponding author upon reasonable request.

## Ethics statements

All animal procedures were reviewed and approved by Case Western Reserve University’s Institutional Animal Care and Use Committee (IACUC) under the protocol 2013-0134.

## References

1. Lynch WD, Hsu R. Ulcerative Colitis. In: StatPearls. Treasure Island (FL): StatPearls Publishing; 2025. Available at: http://www.ncbi.nlm.nih.gov/books/NBK459282/ [Accessed March 27, 2026].

2. Kaur A, Goggolidou P. Ulcerative colitis: understanding its cellular pathology could provide insights into novel therapies. J Inflamm (Lond) 2020;17:15.

3. Aldars-García L, Marin AC, Chaparro M, et al. The Interplay between Immune System and Microbiota in Inflammatory Bowel Disease: A Narrative Review. Int J Mol Sci 2021;22:3076.

4. Chen H, Li H, Liu Z. Interplay of intestinal microbiota and mucosal immunity in inflammatory bowel disease: a relationship of frenemies. Ther Adv Gastroenterol 2020;13:1756284820935188.

5. Ungaro R, Mehandru S, Allen PB, et al. Ulcerative colitis. Lancet 2017;389:1756–1770.

6. Ordás I, Eckmann L, Talamini M, et al. Ulcerative colitis. Lancet 2012;380:1606–1619.

7. Souza RF, Caetano MAF, Magalhães HIR, et al. Study of tumor necrosis factor receptor in the inflammatory bowel disease. World J Gastroenterol 2023;29:2733–2746.

8. Arijs I, De Hertogh G, Machiels K, et al. Mucosal gene expression of cell adhesion molecules, chemokines, and chemokine receptors in patients with inflammatory bowel disease before and after infliximab treatment. Am J Gastroenterol 2011;106:748–761.

9. Ninnemann J, Winsauer C, Bondareva M, et al. TNF hampers intestinal tissue repair in colitis by restricting IL-22 bioavailability. Mucosal Immunol 2022;15:698–716.

10. Horowitz A, Chanez-Paredes SD, Haest X, et al. Paracellular permeability and tight junction regulation in gut health and disease. Nat Rev Gastroenterol Hepatol 2023;20:417–432.

11. Ma TY, Iwamoto GK, Hoa NT, et al. TNF-alpha-induced increase in intestinal epithelial tight junction permeability requires NF-kappa B activation. Am J Physiol Gastrointest Liver Physiol 2004;286:G367–376.

12. Turner JR. Intestinal mucosal barrier function in health and disease. Nat Rev Immunol 2009;9:799–809.

13. Luettig J, Rosenthal R, Barmeyer C, et al. Claudin-2 as a mediator of leaky gut barrier during intestinal inflammation. Tissue Barriers 2015;3:e977176.

14. Atreya I, Atreya R, Neurath MF. NF-kappaB in inflammatory bowel disease. J Intern Med 2008;263:591–596.

15. Tomalka JA, Jesus TJ de, Ramakrishnan P. Sam68 is a regulator of Toll-like receptor signaling. Cell Mol Immunol 2017;14:107–117.

16. Ramakrishnan P, Baltimore D. Sam68 is required for both NF-κB activation and apoptosis signaling by the TNF receptor. Mol Cell 2011;43:167–179.

17. Goodman WA, Basavarajappa SC, Liu AR, et al. Sam68 contributes to intestinal inflammation in experimental and human colitis. Cell Mol Life Sci 2021;78:7635–7648.

18. Gowd V, Kass JD, Sarkar N, et al. Role of Sam68 as an adaptor protein in inflammatory signaling. Cell Mol Life Sci 2024;81:89.

19. Sun W, Qin R, Qin R, et al. Sam68 Promotes Invasion, Migration, and Proliferation of Fibroblast-like Synoviocytes by Enhancing the NF-κB/P65 Pathway in Rheumatoid Arthritis. Inflammation 2018;41:1661–1670.

20. Han S, Xu S, Zhou J, et al. Sam68 impedes the recovery of arterial injury by augmenting inflammatory response. J Mol Cell Cardiol 2019;137:82–92.

21. Qian J, Zhao W, Miao X, et al. Sam68 modulates apoptosis of intestinal epithelial cells via mediating NF-κB activation in ulcerative colitis. Mol Immunol 2016;75:48–59.

22. Overcast GR, Meibers HE, Eshleman EM, et al. IEC-intrinsic IL-1R signaling holds dual roles in regulating intestinal homeostasis and inflammation. J Exp Med 2023;220:e20212523.

23. Lin Q, Zhang S, Zhang J, et al. Colonic epithelial-derived FGF1 drives intestinal stem cell commitment toward goblet cells to suppress inflammatory bowel disease. Nat Commun 2025;16:3264.

24. Morral C, Ghinnagow R, Karakasheva T, et al. Isolation of Epithelial and Stromal Cells from Colon Tissues in Homeostasis and Under Inflammatory Conditions. Bio-protocol 2023;13. Available at: https://bio-protocol.org/en/bpdetail?id=4825&type=0 [Accessed April 12, 2026].

25. Ramakrishnan P, Clark PM, Mason DE, et al. Activation of the Transcriptional Function of the NF-κB Protein c-Rel by O-GlcNAc Glycosylation. Sci Signal 2013;6:ra75.

26. Li M, Wang B, Sun X, et al. Upregulation of Intestinal Barrier Function in Mice with DSS-Induced Colitis by a Defined Bacterial Consortium Is Associated with Expansion of IL-17A Producing Gamma Delta T Cells. Front Immunol 2017;8:824.

27. Takiishi T, Fenero CIM, Câmara NOS. Intestinal barrier and gut microbiota: Shaping our immune responses throughout life. Tissue Barriers 2017;5:e1373208.

28. Fu K, Sun X, Zheng W, et al. Sam68 modulates the promoter specificity of NF-κB and mediates expression of CD25 in activated T cells. Nat Commun 2013;4:1909.

29. Powrie F, Correa-Oliveira R, Mauze S, et al. Regulatory interactions between CD45RBhigh and CD45RBlow CD4+ T cells are important for the balance between protective and pathogenic cell-mediated immunity. J Exp Med 1994;179:589–600.

30. Steiner CA, Koch SD, Evanoff T, et al. The TNFΔARE Mouse as a Model of Intestinal Fibrosis. Am J Pathol 2023;193:1013–1028.

31. Metwaly A, Haller D. The TNFΔARE Model of Crohn’s Disease-like Ileitis. Inflamm Bowel Dis 2024;30:132–145.

32. Ho J, Kurtz CC, Naganuma M, et al. A CD8+/CD103high T cell subset regulates TNF-mediated chronic murine ileitis. J Immunol 2008;180:2573–2580.

33. Collins CB, Ho J, Wilson TE, et al. CD44 deficiency attenuates chronic murine ileitis. Gastroenterology 2008;135:1993–2002.

34. Dionne S, Hiscott J, D’Agata I, et al. Quantitative PCR analysis of TNF-alpha and IL-1 beta mRNA levels in pediatric IBD mucosal biopsies. Dig Dis Sci 1997;42:1557–1566.

35. Cui G, Florholmen J, Goll R. Could Mucosal TNF Transcript as a Biomarker Candidate Help Optimize Anti-TNF Biological Therapy in Patients With Ulcerative Colitis? Front Immunol 2022;13:881112.

36. James JP, Nielsen BS, Langholz E, et al. Estimating tissue-specific TNF mRNA levels prior to anti-TNFα treatment may support therapeutic optimisation in IBD patients. Scand J Gastroenterol 2023;58:1237–1245.

37. Peyrin-Biroulet L, Sandborn WJ, Panaccione R, et al. Tumour necrosis factor inhibitors in inflammatory bowel disease: the story continues. Ther Adv Gastroenterol 2021;14:17562848211059954.

38. Hale LP, Cianciolo G. Treatment of experimental colitis in mice with LMP-420, an inhibitor of TNF transcription. J Inflamm 2008;5:4.

39. Bradford EM, Ryu SH, Singh AP, et al. Epithelial TNF receptor signaling promotes mucosal repair in IBD. J Immunol 2017;199:1886–1897.

40. Reyes EA, Castillo-Azofeifa D, Rispal J, et al. Epithelial TNF controls cell differentiation and CFTR activity to maintain intestinal mucin homeostasis. J Clin Invest 2023;133:e163591.

41. Pope JL, Bhat AjazA, Sharma A, et al. Claudin-1 Regulates Intestinal Epithelial Homeostasis through the Modulation of Notch Signaling. Gut 2014;63:622–634.

42. Mankertz J, Amasheh M, Krug SM, et al. TNFalpha up-regulates claudin-2 expression in epithelial HT-29/B6 cells via phosphatidylinositol-3-kinase signaling. Cell Tissue Res 2009;336:67–77.

43. Oami T, Abtahi S, Shimazui T, et al. Claudin-2 upregulation enhances intestinal permeability, immune activation, dysbiosis, and mortality in sepsis. Proceedings of the National Academy of Sciences 2024;121:e2217877121.

44. Hichino A, Okamoto M, Taga S, et al. Down-regulation of Claudin-2 Expression and Proliferation by Epigenetic Inhibitors in Human Lung Adenocarcinoma A549 Cells. The Journal of Biological Chemistry 2017;292:2411.

45. Heller F, Florian P, Bojarski C, et al. Interleukin-13 Is the Key Effector Th2 Cytokine in Ulcerative Colitis That Affects Epithelial Tight Junctions, Apoptosis, and Cell Restitution. Gastroenterology 2005;129:550–564.

46. Raju P, Shashikanth N, Tsai P-Y, et al. Inactivation of paracellular cation-selective claudin-2 channels attenuates immune-mediated experimental colitis in mice. J Clin Invest 2020;130:5197–5208.

47. He F, Peng J, Deng X, et al. Mechanisms of tumor necrosis factor-alpha-induced leaks in intestine epithelial barrier. Cytokine 2012;59:264–272.

48. Al-Sadi R, Guo S, Ye D, et al. TNF-α Modulation of Intestinal Epithelial Tight Junction Barrier Is Regulated by ERK1/2 Activation of Elk-1. The American Journal of Pathology 2013;183:1871–1884.

