## Supplementary figures and tables for "Epithelial Sam68 is a regulator of barrier integrity and intestinal inflammation in ulcerative colitis"

### Supplemental Figure. S1

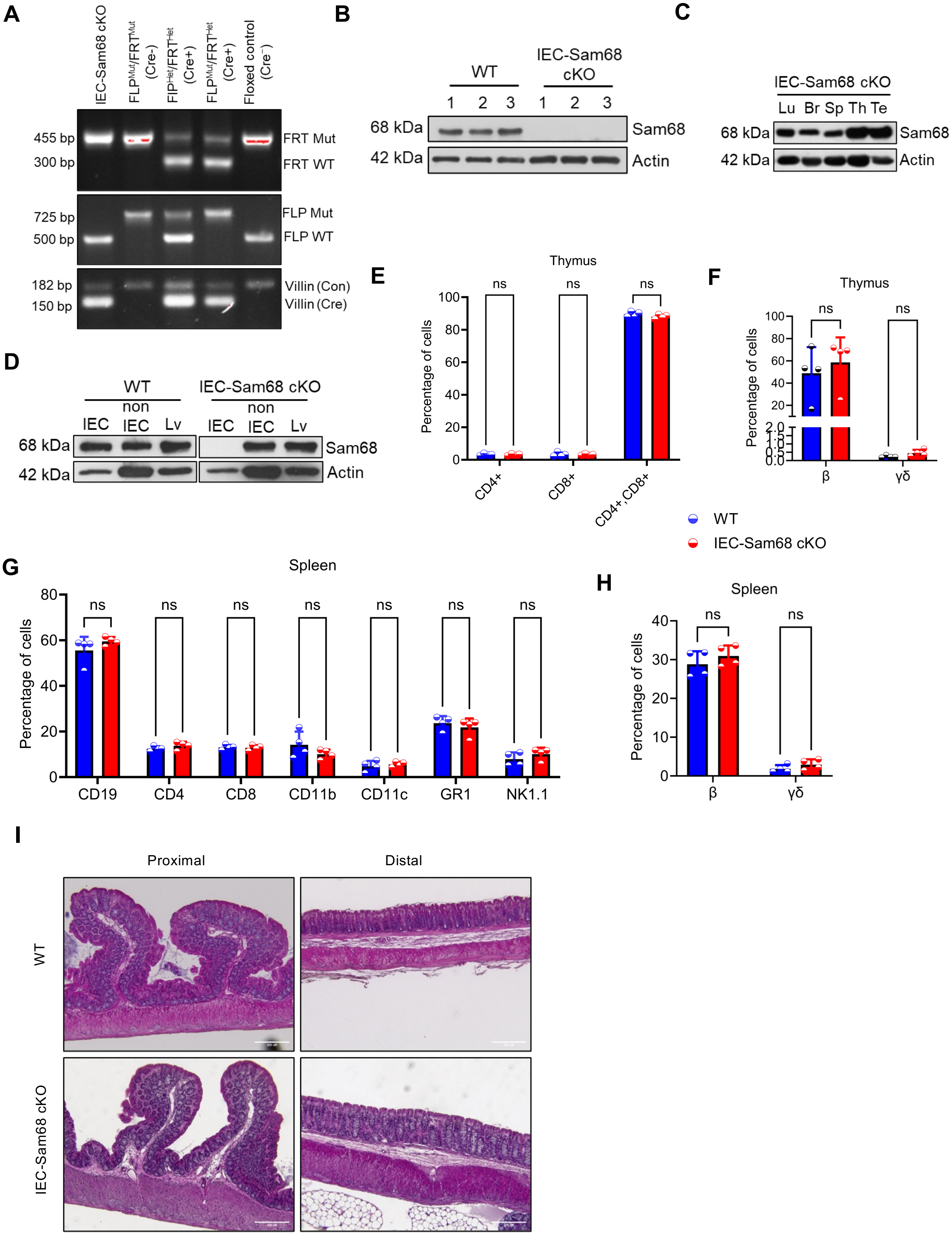

### Supplemental Figure. S2

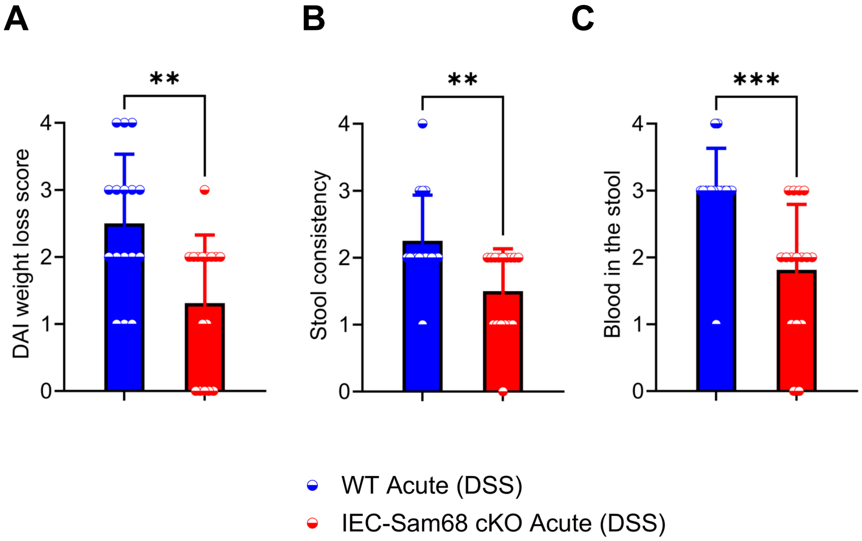

### Supplemental Figure. S3

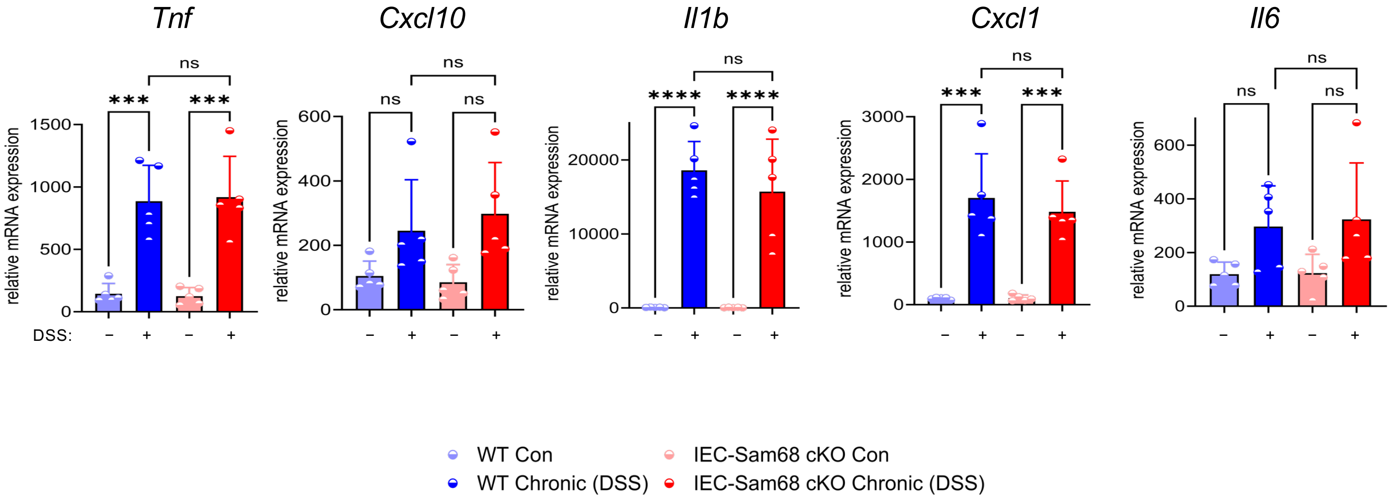

### Supplemental Fig. 4

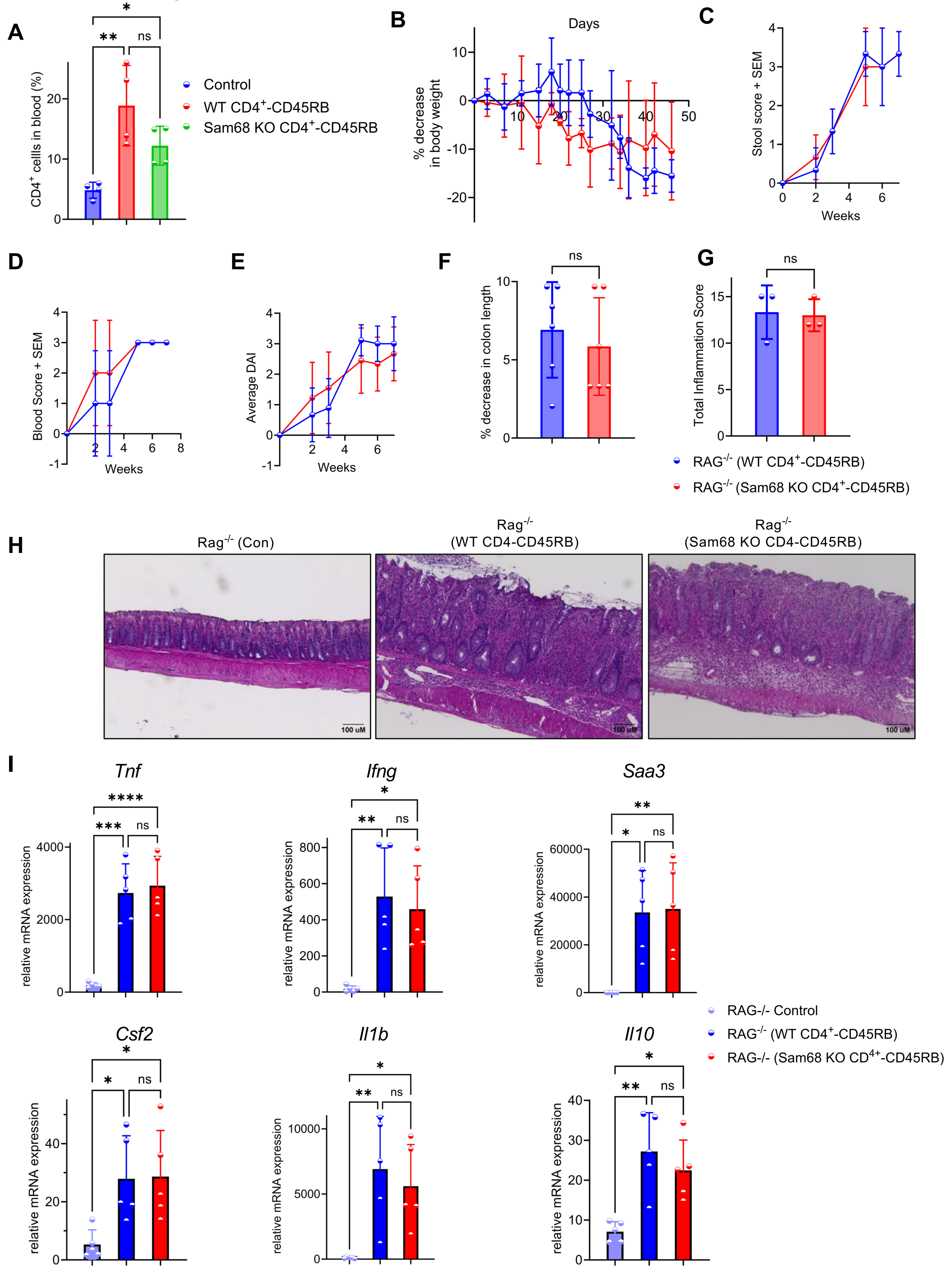

### Supplemental Figure. 5

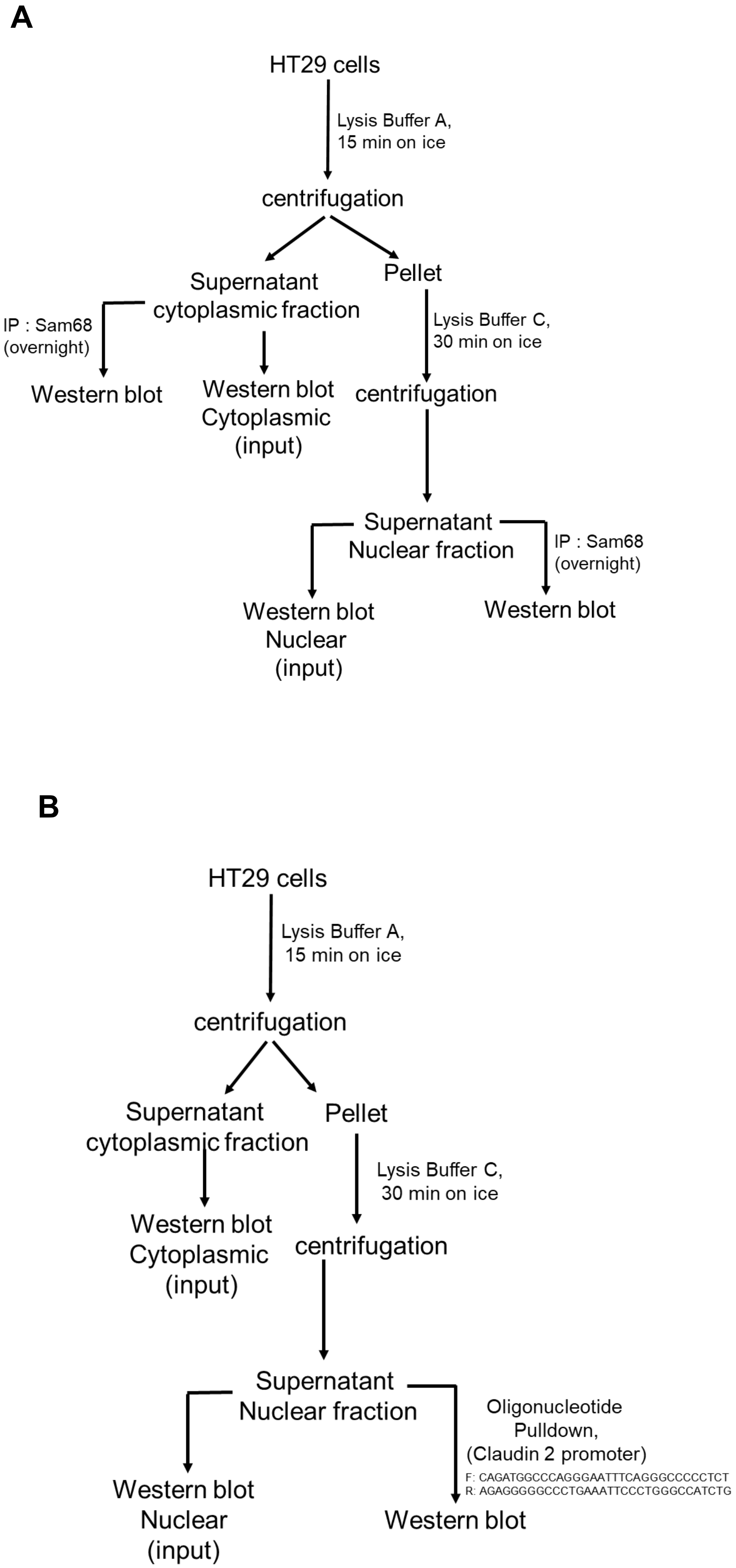

### Supplementary Table S1

| | **Forward** | **Reverse** |
| --- | --- | --- |
| FLPE WT | TGTTTTGGAGGCAGGAAGCACTTG | AAATACTCCGAGGCGGATCACAAG |
| FLPE MUT | CACTGATATTGTAAGTAGTTTGC | CTAGTGCGAAGTAGTGATCAGG |
| FRT | CAGATGCTATTTTGGATCCT | AGATCAGCTTTCAGGATAGC |
| Villin1 16775 | GCCTTCTCCTCTAGGCTCGT | TATAGGGCAGAGCTGGAGGA |
| OIMR9074 | | AGGCAAATTTTGGTGTACGG |

### Supplementary Table S2

| | **Forward 5’-3’** | **Reverse 5’-3’** |
| --- | --- | --- |
| h*L32* | ACAAAGCACATGCTGCCCAGTG | TTCCACGATGGCTTTGCGGTTC |
| h*TNF* | CTCTTCTGCCTGCTGCACTTTG | ATGGGCTACAGGCTTGTCACTC |
| h*CXCL10* | GGTGAGAAGAGATGTCTGAATCC | GTCCATCCTTGGAAGCACTGCA |
| h*iNOS* | TCTTGGTCAAAGCTGTGCTC | CATTGCCAAACGTACTGGTC |
| h*CLDN2* | GTGACAGCAGTTGGCTTCTCCA | GGAGATTGCACTGGATGTCACC |
| h*CLDN1* | CTGCTGCTTCTCTCTGCCTT | GCTGGAAGGTGCAGGTTTTG |
| h*A20* | AAGCTGTGAAGATACGGGAGA | CGATGAGGGCTTTGTGGATGA |
| m*Il6* | TAGTCCTTCCTACCCCAATTTCC | TTGGTCCTTAGCCACTCCTTC |
| m*L32* | AAGCGAAACTGGCGGAAAC | TAACCGATGTTGGGCATCAG |
| m*Saa3* | TGCCATCATTCTTTGCATCTTGA | CCGTGAACTTCTGAACAGCCT |
| m*Ifng* | CAAAAGGATGGTGACATGAA | TTGGCAATACTCATGAATGC |
| m*Il1b* | GCAACTGTTCCTGAACTCAACT | ATCTTTTGGGGTCCGTCAACT |
| m*Tnf* | CTACTCCCAGGTTCTCTTCAA | GCAGAGAGGAGGTTGACTTTC |
| m*Cxcl10* | AGGACGGTCCGCTGCAA | CATTCTCAGTGGCCCGTCAT |
| m*Il10* | ATTTGAATTCCCTGGGTGAGAAG | CACAGGGGAGAAATCGATGACA |
| m*Cxcl1* | CTGGGATTCACCTCAAGAACATC | CAGGGTCAAGGCAAGCCTC |
| m*Csf2* | ATCAAAGAAGCCCTGAACCTC | CCCGTAGACCCTGCTCGAATAT |
