## Supplementary figure legends for "Epithelial Sam68 is a regulator of barrier integrity and intestinal inflammation in ulcerative colitis"

### Supplementary Figure 1 Generation & Baseline Characterization of IEC-specific Sam68 cKO Mice

**(a)** PCR genotyping; **(b)** IEC-Sam68 cKO confirmation by western blotting; **(c)** Sam68 distribution in other tissues from IEC-Sam68 cKO mice by western blotting; **(d)** Confirming Sam68 presence in non-IECs from IEC-Sam68 cKO mice by wester blotting; Major hematopoietic cell populations in IEC-Sam68 cKO mice are not affected by Sam68 deficiency. Flow cytometric analysis of hematopoietic populations in thymus **(e and f)** and spleen (**g and h**) comparing WT and IEC-Sam68 cKO mice; **(i)** Baseline histology (H&E staining) of WT and IEC-Sam68 cKO mice proximal and distal colon. bar graphs represent the average of four mice per genotype.

### Supplementary Figure 2 IEC-Sam68 cKO mice exhibit resistant to DSS-induced acute intestinal inflammation

WT and IEC-Sam68 cKO littermate mice were supplemented with 3% DSS in their drinking water for 6 days and sacrificed on day 7. **(a)** DAI weight loss score; **(b)** Stool consistency; **(c)** Blood in the stool. Data is presented as mean ± SEM. Statistical significance was determined using an unpaired two-tailed Student’s t-test or a nonparametric test, as appropriate. *$p < 0.05$, **$p < 0.01$, ***$p < 0.001$, ****$p < 0.0001$.

### Supplementary Figure 3 Pro-inflammatory gene expression profile of WT and IEC-Sam68 cKO mice colon following DSS-induced chronic intestinal inflammation

Pro-inflammatory gene expressions; Data is expressed as mean ± SEM (ordinary one-way ANOVA, multiple comparisons). $*p < 0.05$, $**p < 0.01$, $***p < 0.001$, $****p < 0.0001$.

**Supplementary Figure 4 Sam68 expression in T cells do not contribute significantly to colitis**

$CD4^{+}CD45RB^{high}$ T cells were purified from either WT or global Sam68 KO donor mice and transferred them to sex-matched $Rag2^{-/-}$ mice via i.p. injection**. (a)** Flow cytometric analysis of CD4+ cells in blood; **(b)** percentage decrease in body weight; **(c)** Stool Score; **(d)** Blood Score; **(e)** Average DAI (average of weight loss score, stools score, and blood score); **(f)** Percentage decrease in colon length; **(g)** Total inflammation score (histology); **(h)** Representative photos of colon (H&E staining); **(i)** Inflammatory gene expression in colon of $RAG^{-/-}$ mice. Direct comparison of two groups using two tailed unpaired t test. All data represent mean ± SEM (n = 3-5 recipient mice/group; All data represented as mean ± SEM. $*p < 0.05$, ns not significant)

**Supplementary Figure 5 (a)** Schematic workflow for immunoprecipitation; **(b)** Schematic workflow of cytoplasmic and nuclear fractionation and oligonucleotide pull-down assay.
