## Supplementary methods for "Epithelial Sam68 is a regulator of barrier integrity and intestinal inflammation in ulcerative colitis"

### Supplementary Materials and methods

#### Reagents and antibodies

Recombinant human TNF-α was purchased from BioLegend. Dextran sodium sulfate was purchased from MP Biomedicals (LLC, #160110). Fluorescein isothiocyanate–dextran (FITC-Dextran) was purchased from Sigma. Antibodies against the following proteins were used in this study: Sam68 (sc-1238, Santa Cruz Biotechnology), IκBα (sc-371, Santa Cruz Biotechnology), c-Rel (D4Y6M, Cell Signaling Technology), p-65 (F6 and C20, Santa Cruz Biotechnology), p50 (D4P4D, Cell Signaling Technology), lamin A/C (H-110, Santa Cruz Biotechnology), actin (C4, Santa Cruz Biotechnology), claudin-2 (12H12, ThermoFisher), claudin-1 (13050-1-AP, Proteintech), ZO 1 (1G4A1, Protein tech), claudin-3 (16456-1-AP, Proteintech), claudin-4 (16195-1-AP, Proteintech). Cell suspensions were stained with antibodies against one or more of the following proteins for flow cytometric analysis: CD4, CD45RB, CD8, TCR β, TCR γ/δ, CD19, Ly-6G/Ly-6C, CD11b, NK1.1, and CD11c for flow cytometric analysis were purchased from BioLegend (San Diego, CA).

#### Cells

Human colon adenocarcinoma derived HT29 cells were obtained from ATCC. Control and Sam68 knockout HT29 cells were grown in DMEM media supplemented with 100 U/mL penicillin/streptomycin, 4 mM L-glutamine and 10% fetal bovine serum. All the cells were incubated at 37 ℃ with 5% $CO_2$. Cells were routinely tested for mycoplasma contamination and only mycoplasma negative cells were used in all the experiments. HT29 cells were also validated in house through STR sequencing at our genomics core facility.

#### Generation of CRISPR/Cas9 mediated knockout cells

The CRISPR/Cas9-mediated knockdown of Sam68 in HT29 cells was performed as previously described.[15] Briefly, wildtype (WT) HT29 cells were incubated with lentiviral supernatants expressing vector control or Sam68 gene specific guide RNA with 8 µg/mL polybrene transfection reagent for 24h. Cells were selected with 500 µg/mL of hygromycin, and single cell clone populations were generated, expanded, and tested by Western blotting for expression of the protein of interest. Guide RNA for Sam68 Forward: 5’CACCGCGGTGCGTCAGACGCCGTCT, Reverse: 5’CAGACGGCGTCTGACGCACCGCAAA.

#### Validation of IEC-specific Sam68 deletion

IEC-specific deletion of Sam68 was validated by Western blot analysis of epithelial and non-epithelial fractions isolated from mouse colon tissues. Colons were thoroughly washed in ice-cold PBS and subjected to EDTA-based epithelial stripping to selectively detach IECs, as described previously with slight modifications.[24] Briefly, tissues were incubated in EDTA-PBS with gentle agitation to release IECs, and the resulting supernatant was collected as the epithelial (IEC) fraction. The remaining tissue, enriched for lamina propria cells, was retained as the non-epithelial (non-IEC) fraction. To further validate tissue specificity, Sam68 expression was also assed in multiple non-intestinal organs, including liver, lungs, spleen, thymus, and testis. Total cell lysates were prepared by suspending the cells in the lysis buffer (1.0% triton-X100, 20 mM HEPES (pH 7.6), 0.1% SDS, 0.5% Sodium deoxycholate, 150 mM NaCl, 1mM EDTA, and complete protease inhibitor cocktail) and rotating at 4 ℃ for 20 min. For Western blot analysis, equal amounts of protein lysates were resolved on 9% SDS-PAGE gels, transferred onto nitrocellulose membranes, probed with indicated antibodies and visualized by enhanced chemiluminescence.

#### T-Cell Transfer Colitis

Colitis was induced in *Rag*-deficient mice ($Rag2^{-/-}$) by adoptive transfer of $CD4+CD45RB^{high}$ T cells, as previously described.[29] Total CD4+ T cells were collected from freshly harvested spleens of WT and Sam68 KO C57BL6/J mice by magnetic sorting with MojoSort CD4 T cell Isolation Kit (480033, BioLegend). Subsequently, purified CD4+ T cells were sorted according to the expression of CD45RB (40-50%, high expression level) on a Symphony S6. Sorted

$CD4+CD45RB^{hi}$ T cells were washed and resuspended in cold PBS for a final concentration of $1 \times 10^6$/mL. Subsequently $0.5 \times 10^6$ CD4+CD45RB T cells were injected intraperitonially into each of 6-7 weeks old, sex-matched, recipient $Rag2^{-/-}$ mice. Experimental control $Rag2^{-/-}$ mice were injected with cold PBS alone. Following transfer, body weight of the $Rag2^{-/-}$ mice was measured every three days and disease onset, progression, and severity were assessed based on weight loss, stool consistency, and rectal bleeding. Mice were euthanized and analyzed 6 weeks post-adoptive transfer.

#### Dextran sulfate sodium (DSS)-induced epithelial injury

Age- and sex-matched IEC-Sam68 cKO mice and their floxed littermate controls (WT mice) were co-housed both prior to and throughout the experimental period to minimize variations in gut microbiota composition. Mice were administered 3% dextran sulfate sodium (DSS; MP Biomedicals, LLC, #160110) in their drinking water to induce epithelial injury. Mice were treated with DSS for either 6 consecutive days, followed by one day of regular water (euthanized on day 7, “acute” model), of for three cycles of 6 days DSS followed by 14 days regular water (euthanized on day 60, “chronic” model). In both cases, body weight was monitored daily and weight loss was expressed as the percentage decrease from the initial body weight.

Disease onset, progression, and severity were assessed based on weight loss, stool consistency, diarrhea frequency, and rectal bleeding. Each mouse was assigned a disease activity index (DAI) score ranging from 0 to 4 for each parameter: A. Stool consistency**:** 0=hard, 1=normal, 2=loose but still shaped, 3=loose and shapeless, 4 = clear diarrhea. B. Fecal blood content:0=no blood, 1=hemoccult test +/-, 2 = hemoccult test + (microscopic blood present, not visible), 3 = visible traces of blood in feces, 4 = clear macroscopic bleeding (visible blood drops in the cage). C. Weight loss: 0 = <1% decrease from baseline, 1 = 1–5% decrease, 2 = 5–10% decrease, 3 = 10–15% decrease, 4 = >15% decrease. Mice were euthanized on day 7 (acute) or day 60 (chronic) for tissue collection and further analysis.

#### Colon histopathology

Full-length colon tissues were harvested from both control and experimental groups. Colon length was measured from the distal end of the cecum to the rectum. Colons were flushed with phosphate-buffered saline (PBS) to remove fecal contents, filleted longitudinally, and processed for histological analysis. For hematoxylin and eosin (H&E) staining, colons were fixed overnight in Bouin’s solution. For immunofluorescence analysis, tissues were fixed in 4% paraformaldehyde. Following fixation, colons were rinsed in ethanol, embedded in paraffin, sectioned at a thickness of 3 μm, and stained with H&E. Histological scoring was performed in a blinded manner by a board-certified pathologist using a well-established scoring system.[37] The total inflammatory score (TIS) was calculated from the scores for five individual components: degree of ulceration, re-epithelialization, active inflammation, chronic inflammation, and transmural inflammation. Histological images were acquired using a Cytation 5 cell imaging multi-mode reader (BioTek Instruments, Winooski, VT, USA) equipped with Gen5™ software for image acquisition and analysis.

#### Primary intestinal organoids

Mouse colon organoids were established as previously described with minor modifications.[17,24] Colonic epithelial crypts were isolated from adult (8- to 12-week-old) WT or IEC-Sam68 cKO mice. Briefly, colons were excised, opened longitudinally, washed extensively with ice-cold PBS, and cut into small fragments. Tissue pieces were incubated in PBS containing 2.5 mM EDTA to facilitate epithelial crypt isolation, followed by vigorous shaking to release crypts. Isolated crypts were filtered, washed, and counted. Crypts were resuspended in 50% conditioned medium at a concentration of $10^6$ crypts/mL. Subsequently, 25 μL of crypt suspension was mixed 1:1 with Matrigel basement membrane preparation (Corning), and 15 μL droplets were seeded onto 12-well tissue culture plates. Plates were incubated at 37 ℃ for 30 min to allow Matrigel polymerization, followed by the addition of 700 μL conditioned medium supplemented with 10 μM

Y27632, and 10 µM SB431542. Organoids were maintained at 37 ℃ in a humidified incubator with 5% $CO_2$, and culture medium was replenished every 2-3 days. Fully developed organoids on day 9 were used for experiments.

#### RNA-sequencing

RNA quantity was measured using a Qubit Fluorometer (Invitrogen), and RNA integrity was assessed on a TapeStation 4200 system (Agilent). Ribosomal RNA was depleted using the NEBNext rRNA Depletion Kit v2 (New England Biolabs). RNA-seq libraries were prepared with the NEBNext Ultra II directional RNA Library Prep Kit (New England Biolabs) following the manufacturer’s protocol. Final libraries were evaluated on the Agilent TapeStation 4200, quantified by qPCR, and pooled at equimolar concentrations. Pooled libraries were diluted, denatured, and loaded onto an Illumina NextSeq 550 platform for single read sequencing.

#### RNA extraction and qPCR analysis

Total RNA was isolated from cultured cells using the DNAaway RNA miniprep kit (Bio Basic), and from colon tissue samples using TRIzol-based extraction (Invitrogen). RNA yields were quantified by NanoDrop spectrophotometer, and 1 µg of total RNA was used for complementary DNA (cDNA) synthesis using the High-Capacity cDNA Reverse Transcription Kit (Applied Biosystems, Cambridge, MA). Quantitative real-time PCR (qPCR) was performed using SYBR Green Master Mix (Applied Biosystems) following manufacturer’s protocol on a Bio-Rad real time PCR system. Primer sequences for are provided in Supplementary **Table S2**. Each experimental condition included technical triplicates and was validated across at least three independent biological replicates. Gene expression levels were normalized to the housekeeping gene *L32* and quantified using the $\Delta\Delta Ct$ method.

#### In vivo Intestinal Permeability

In vivo intestinal permeability was assessed using the FITC-dextran assay as previously described with slight modifications.[26] Mice were treated with 3% DSS in drinking water for 6 days, after which DSS was replaced with regular water on day 6. Mice were fasted overnight, and blood samples were collected the following morning via tail nicking to obtain baseline (pre-gavage) fluorescence measurements. Subsequently, mice were orally gavaged with 150 µL of 80 mg/mL FITC-dextran (4 kDa; Sigma-Aldrich). The timer was started upon gavaging the first mouse, and the time of the last gavage was recorded to ensure uniform timing for blood collection. At 4 hours of post-gavage, blood was collected again via tail vein. Samples were centrifuged at 5,000 rpm for 10 minutes, and plasma was collected and transferred to new microcentrifuge tubes. Fluorescence intensity in plasma samples was measured using a spectrofluorometer (instrument details) at an excitation wavelength of 485 nm and an emission wavelength of 530 nm. Intestinal permeability was quantified as relative fluorescence units (RFUs), calculated by subtracting background fluorescence (PBS blank) and pre-gavage values from the post-gavage fluorescence measurements.

#### Immunofluorescence staining

Paraffin-embedded colon tissue sections were deparaffinized in xylene and rehydrated through a graded ethanol series. Endogenous peroxidase activity was quenched by incubating the sections in 3% hydrogen peroxide ($H_2O_2$) for 10 minutes. Following PBS washes, tissue permeabilization was performed using 0.2% Triton X-100 for 15 minutes. Antigen retrieval was carried out in sodium citrate buffer (10 mM, pH 6.0) using a heat-mediated unmasking method. After cooling and additional PBS washes, non-specific binding was blocked with 5% fetal bovine serum (FBS) for 30 minutes at room temperature. Sections were then incubated overnight at 4°C with primary antibodies diluted in 1% FBS. After thorough PBS washes, the sections were incubated with fluorophore-conjugated secondary antibodies for 1 hour at room temperature. Nuclear counterstaining was performed using DAPI mounting medium, and slides were visualized using a fluorescence microscope (Cytation 5 cell imaging multi-mode reader (BioTek Instruments, Winooski, VT, USA) equipped with Gen5™ software for image acquisition and analysis).
